# Rix1 binding drives Mdn1 activation during ribosome biogenesis

**DOI:** 10.64898/2026.12.09.772629

**Authors:** Malak Elnaggar, Heonhwa Choi, Emily F. Kessler, Abigail Rubino, Haleema Shahid, Marc R. Gartenberg, Keith J. Mickolajczyk

## Abstract

Ribosome biogenesis is amongst the most ATP-expensive processes in cell biology. The essential AAA ATPase Mdn1 drives two steps in ribosome maturation by extracting assembly factor proteins embedded in ribosomal RNA to promote largescale refolding. The mechanism by which this massive mechanoenzyme coordinates the activities of its six tandem AAA domains, its long tail which includes a >20-nm long rigid linker domain, and its C-terminal substrate-binding domain to drive extraction remains unknown. Here, using a combination of single-molecule, bulk enzymology, and structural biology approaches, we show that Mdn1 operates by a division of labor amongst its AAA domains. The allosteric binding protein Rix1 interacts with Mdn1 at the helix 2 insertion of its AAA2 domain and increases the overall ATPase rate twofold. Mutational analysis reveals that activation occurs at the AAA5 domain. Autoactivated Mdn1 mutants, as well as the Mdn1-Rix1 complex, reveal a major ATP-dependent conformational change where the linker domain swings a full 90° while simultaneously twisting. Our data suggest that this powerstroke-like conformational change, powered by ATP hydrolysis at AAA5, drives assembly factor extraction.

## INTRODUCTION

The biogenesis and maintenance of new ribosomes is the most ATP-expensive set of processes in cell biology ^1–3^. Consumers of this energy budget include ATPase mechanoenzymes, which chaperone pre-ribosomal maturation by extracting assembly factor proteins embedded in the ribosomal RNA to destabilize long-lived folding intermediates^4–7^. One such ATPase is Mdn1 (Rea1 in *Saccharomyces cerevisiae*) which is known to drive two separate steps of pre-60S (large ribosomal subunit) biogenesis in *S. cerevisiae* – extraction of Ytm1 to drive pre-60S refolding prior to nucleolar export, and extraction of Rsa4 to drive pre-60S refolding prior to nuclear export^5,8–10^. Mdn1 is conserved across eukaryotes and is essential for life^11^. Mdn1 variants are connected to neurodevelopmental disorders^12^. Meanwhile, overexpression of Mdn1 is associated with proliferative cancers, and early work suggests it is a promising anticancer therapeutic target^13,14^. However, the mechanism by which it couples ATP binding and hydrolysis to Ytm1/Rsa4 extraction is poorly understood.

Mdn1 belongs to the AAA (ATPase associated with various activities) family of mechanoenzymes, which includes ∼100 members in humans^15–17^. Canonically, AAA mechanoenzymes self-assemble into homohexameric rings and transduce the chemical energy from ATP hydrolysis into mechanical work to processively thread substrates through the central pore of the ring^15,18^. Within this mechanism, the AAA protomers form a spiral staircase structure, and act in a sequential and coordinated fashion such that their division of labor is approximately equal^19,20^. Mdn1 is unlikely to use this canonical pore threading mechanism. Structurally, it is most similar to the AAA motor protein dynein, which has asymmetric division of labor in its AAA domains and generates a powerstroke to walk along microtubules^21–23^. Mdn1 is an unusually large enzyme, 4,717 amino acids (aa) long in *Schizosaccharomyces pombe*, with a domain structure that includes a short (130 aa) N domain, six successive AAA domains that fold into a pseudohexameric ring, an ∼1800 aa linker that comprises an ∼20 nm long rod-shaped stack of α-helices, a 517 aa D/E-rich region that is likely disordered, and a C-terminal MIDAS (metal ion-dependent adhesion site) domain (**Fig. 1a**)^24–26^. The MIDAS domain, not the AAA ring, interacts with the Ytm1/Rsa4 substrates^27–31^, and serves as a catch-bonding adapter protein to transmit force during extraction^32^. The six AAA domains are unique from one another in sequence and structure, and form an asymmetric ring^25^. While all six AAA domains can bind ATP, only AAA2-5 possess the Walker B residues required for ATP hydrolysis^5,25,33^. The ATPase activity of Mdn1 does not display positive cooperativity with ATP concentration like typical AAA enzymes, suggesting that the four active domains may hydrolyze ATP with relative independence^34^. Each AAA domain also has a helix-2 insertion (H2i), which may facilitate communication between the domains around the central pore^5^. The H2is of AAA1, AAA3, and AAA5 are short β-hairpins, while the H2is of AAA2, AAA4, and AAA6 are larger and also include α-helical bundles (**Fig 1a, b**)^10,25,26^. Importantly, the AAA2 H2i also serves as the binding site for Rix1, a pre-60S-associated protein that anchors Mdn1 onto the particle prior to extracting Ytm1/Rsa4^35^. The degree to which the AAA domains divide labor to drive extraction remains poorly understood.

**Figure 1.**
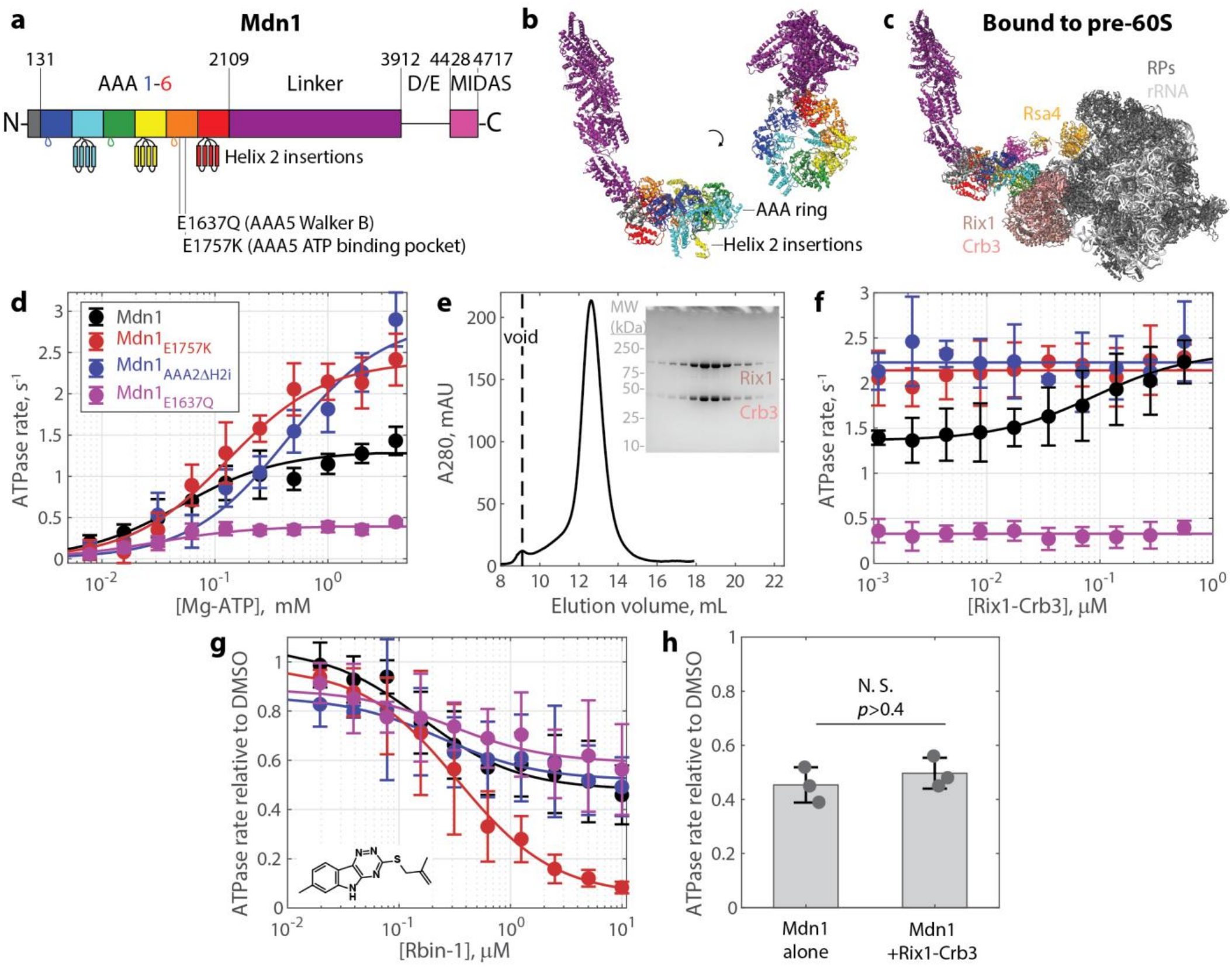
Rix1-Crb3 binding activates the ATPase rate of Mdn1. (a) Domain diagram of Mdn1 from *Schizosaccharomyces pombe* highlighting the helix 2 insertion (H2i) of each AAA domain and the location of AAA5 mutants. (b) Model of Mdn1 with AMP-PNP adapted from protein database (PDB) models 6OR5 and 6OR6^25^. Colors match panel a. Mdn1 is in the undocked conformation; the MIDAS domain is not detected and AAA2-H2i occupies the bottom of the AAA ring central pore. (c) Model of Mdn1 from *Saccharomyces cerevisiae* bound to a pre-60S ribosomal precursor, adapted from PDB model 6YLH^37^. Mdn1 colors match panel a. Mdn1 is in the docked conformation, with the MIDAS domain visible and bound to both the AAA ring and Rsa4. Mdn1 associates with the pre-60S by binding to Rix1 via its AAA2-H2i. It is not known how ATP binding is coupled to Mdn1-driven extraction of Rsa4, dissociation of Mdn1 and Rix1-Crb3, and pre-60S refolding. (d) The ATPase rate of four Mdn1 constructs as a function of Mg-ATP concentration. Data shown as mean ± standard deviation (SD) for N=4 repeats using at least 3 unique preparations of each construct. Solid lines show Michael-Menten fits. (e) Elution profile of co-expressed recombinant Rix1 and Crb3 on a Superose 6 Increase 10/300 GL column, with SDS-PAGE gel of the peak fractions shown inset. The proteins coelute at a volume consistent with a 2:2 heterotetramer. (f) The ATPase rate of four Mdn1 constructs as a function of Rix1-Crb3 tetramer concentration (1 mM Mg-ATP). Color code matches panel d. Data shown as mean ± SD for N=3 repeats using at least 2 unique preparations of each Mdn1 and Rix1-Crb3. Solid lines show fit to a sigmoidal dose response curve for wild-type Mdn1 and average value for Mdn1 mutants. (g) The relative ATPase rate of four Mdn1 constructs as a function of Rbin-1 (1 mM Mg-ATP). Color code matches panel d. Data shown as mean ± SD for N=4 (Mdn1 and Mdn1_E1757K_) or N=3 (Mdn1_AAA2ΔH2i_ and Mdn1_E1637Q_) repeats using at least two preparations or each construct. Solid lines show fits to a sigmoidal dose response curve. Inhibitor structure is shown inset. (h) The relative ATPase rates of Mdn1 with saturating Mg-ATP (1 mM) and Rbin-1 (10 µM) with and without Rix1-Crb3 (0.56 µM). Each of 3 measurements using at least 2 unique preparations of each protein shown, as well as mean ± SD. Results of a 2-sample 2-sided t-test shown inset.

There are two well-characterized conformations of Mdn1 known from cryoEM structures. The first is the undocked conformation, initially solved for *S. pombe* Mdn1 in the presence of the non-hydrolyzable ATP analog AMP-PNP. Here the AAA ring is flat, the linker juts off from the AAA ring at a 120° angle, and the D/E-rich region and MIDAS domain are unresolved, likely due to flexibility (**Fig. 1b**)^25,26^. Adding different nucleotides to Mdn1 does not yield a distinct solvable 3D structure, although there are some changes in minor populations in 2D classes^36^. The AAA2 H2i occludes the bottom of the central pore, while the AAA4 H2i is positioned below the ring but away from the pore. The MIDAS domain does not stably dock onto the ring in this conformation due to intramolecular tension from stretching out the D/E-rich region the ∼24 nm required to reach the docking site on top of AAA3-4^25,34^. Current models propose that this conformation represents the autoinhibited state of Mdn1. The second conformation is the docked conformation (**Fig. 1c**). Here the ring is no longer planar, with AAA3-4 depressing lower. The MIDAS domain docks at this depressed position, and inserts its MIDAS loop through the central pore of the ring^25,35^. The linker domain appears unchanged. Importantly, the AAA2 H2i gets displaced from the bottom of the pore, and the AAA4 H2i takes its place. Known ways to promote the docked conformation include addition of the noncompetitive Mdn1 inhibitor Rbin-1, which likely directly stabilizes MIDAS docking^25,33,34^; deletion of the AAA2 H2i and addition of AMP-PNP^26^; and binding to the pre-60S, which stabilizes docking by engaging the catch bond between MIDAS and Ytm1/Rsa4^32,37^. Current models suggest that the docked conformation represents the activated state of Mdn1. Consistently, deletion of the AAA2 H2i increases the ATPase rate of *S. cerevisiae* Mdn1^26^. However, it remains unknown which AAA domains drive this higher activity or what the ATP-dependent conformational dynamics are. While the two known conformations can explain how Mdn1 engages with Rix1 and Ytm1/Rsa4, they do not explain how ATP binding and hydrolysis lead to force generation and extraction.

Three lines of evidence suggest that AAA5 may be the site of Mdn1 activation and the primary driver of large-scale conformational changes associated with Ytm1/Rsa4 extraction. First, whereas AAA1-4 and AAA6 show nucleotide density in the highest resolution map of Mdn1 in the undocked conformation, AAA5 is in the open state with no nucleotide density (**Fig. S1a**)^25^. Consistently, native mass spectrometry shows that Mdn1 purified without nucleotides most frequently retains 5 ADP molecules, and that addition of ADP or AMP-PNP fills the sixth pocket. Coupled with the result that a Walker B mutation in AAA5 substantially decreases the ATPase rate^25^, these data suggest that AAA5 exchanges nucleotide. Second, AAA5 forms direct contacts with the AAA2 H2i and potentially biases the ATP binding pocket into the open state, suggesting how removal of this insertion might lead to faster AAA5 nucleotide exchange^25,26^. Simultaneously, AAA5 forms contacts with the linker domain, providing a route for how AAA5 might promote large-scale linker rearrangements (**Fig. S1b**). Third, an uncharacterized mutation in Mdn1 was identified in a genetic screen for defects in heterochromatic RNA clearance and epigenetic inheritance^38^. While the potential role of Mdn1 in this cellular process is unclear, the position of this mutation, E1757K, is in the pre-sensor II insert of AAA5, a likely communicator of ATP binding or hydrolysis. Indeed, E1757 is just downstream of the AAA5 pore loop and juts directly into the ATP binding pocket - likely adjacent to the R-finger and pointing towards the Walker A and Walker B motifs (**Fig. S1c**). The resulting phenotype from this mutation reinforces the functional importance of AAA5 *in vivo*. Nonetheless, the direct role of AAA5 in Mdn1 activation remains hypothetical.

The current work characterizes the activated ATPase cycle of Mdn1, and directly probes the role of AAA5 as the main site to generate large-scale conformational changes in response to pre-60S engagement. Using recombinant proteins, we find that Rix1 binding increases the overall ATPase rate of Mdn1. This activation requires an intact AAA5 domain. Structural analysis shows that activation leads to an ATP-dependent conformational change where the linker domain both twists and rocks a full 90° in the direction of Rix1. Our results suggest that AAA5 is the main ATPase domain in Mdn1, and that turnover at this site leads to a powerstroke-like motion of the linker domain that promotes Ytm1/Rsa4 extraction during ribosome biogenesis.

## RESULTS

### Rix1 binding activates Mdn1 ATPase activity at the AAA5 domain

To directly probe the hypothesis that Rix1-Crb3 binding at the helix 2 insertion of AAA2 leads to closure and activation of AAA5, we recombinantly expressed and purified a series of *Schizosaccharomyces pombe* Mdn1 constructs (**Fig. 1a-c**; see methods)^25,33,34^. Our constructs were full-length wild-type Mdn1 (Mdn1); Mdn1 with the helix 2 insertion of the AAA2 domain, the putative Rix1 binding site^35^, removed and replaced with a short, flexible linker (Mdn1_AAA2ΔH2i_); screen-derived Mdn1 with a charge flip mutation in the AAA5 pre-sensor II insert (Mdn1_E1757K_); and Mdn1 with AAA5 rendered incompetent for ATP hydrolysis by a Walker B mutation (Mdn1_E1637Q_). We measured the steady-state basal ATPase activity of each construct using an NADH-coupled assay (**Fig. 1d**). Mdn1 displayed a k_cat_ of 1.3 ± 0.1 s^-1^ and a K_M_ of 0.05 ± 0.03 µM, consistent with previous measurements^34^. Mdn1_AAA2ΔH2i_ displayed a k_cat_ of 2.9 ± 0.5 s^-1^ and a K_M_ of 0.44 ± 0.24 µM, supporting previous reports of an accelerated ATPase rate^26^. Mdn1_E1757K_ displayed a similarly accelerated ATPase rate, with a k_cat_ of 2.4 ± 0.2 s^-1^ and a K_M_ of 0.13 ± 0.04 µM. Finally, Mdn1_E1637Q_ displayed a diminished ATPase rate, with a k_cat_ of 0.40 ± 0.05 s^-1^ and a K_M_ of 0.03 ± 0.02 µM, consistent with previous reports^25^. Hence, Mdn1_AAA2ΔH2i_ and Mdn1_E1757K_ display similar autoactivation.

We next sought to activate Mdn1 by mixing it with its docking partner on the pre-60S, Rix1. We expressed and purified recombinant Rix1 in complex with Crb3 – a binding partner requirement for solubility^35^. The two proteins co-eluted on size exclusion chromatography at a position consistent with the known 2:2 stoichiometry (**Fig. 1e**)^37^. We mixed this complex, hereafter referred to as Rix1-Crb3, with our Mdn1 constructs and measured the resulting steady-state ATPase rate. Mdn1 displayed single-site, saturatable allosteric activation in response to Rix1-Crb3, with a top value of 2.4 ± 0.2 s^-1^, a bottom value of 1.4 ± 0.1 s^-1^, and a K_1/2_ of 0.09 ± 0.07 µM (**Fig. 1f**). Mdn1_AAA2ΔH2i_ did not respond to Rix1-Crb3, as expected upon loss of the Rix1-Crb3 binding motif. Mdn1_E1757K_ and Mdn1_E1637Q_ similarly did not respond to Rix1-Crb3, even though they harbor an intact AAA2 H2i. Hence, an intact AAA5 domain is required for Rix1-driven allosteric activation of Mdn1. Furthermore, the two means of activating Mdn1 – by binding Rix1 at the AAA2 helix 2 insertion and by mutating AAA5 – are nonadditive. Indeed, all fully activated ATPase rates of our Mdn1 constructs with or without Rix1-Crb3 were within error of each other. These results suggest that deleting the AAA2 helix 2 insertion, binding it with Rix1, and mutating AAA5 at E1757K, all induce the same end effect of closing AAA5 to increase ATPase activity.

To further probe similarities in the different means of activating Mdn1 ATPase activity, we used Me-Rbin-1, hereafter referred to as Rbin-1 for simplicity (differing only by a single methyl group, see Methods, **Fig. 1g**), a reversible noncompetitive small molecule inhibitor of Mdn1^33,34^. Addition of Rbin-1 inhibited Mdn1 with an EC50 of 0.22 ± 0.11 µM and a bottom plateau of 0.47 ± 0.06 (**Fig. 1g**), consistent with previous measurements^34^. Mdn1_AAA2ΔH2i_ and Mdn1_E1637Q_ matched the wild-type, with EC50 values of 0.24 ± 0.24 µM and 0.29 ± 0.38 µM and bottom plateaus of 0.52 ± 0.05 and 0.59 ± 0.07, respectively. Inhibition of Mdn1_E1757K_ displayed a comparable EC50 (0.34 ± 0.10 µM), but a near complete bottom plateau of 0.05 ± 0.05. Activation Mdn1 with Rix1-Crb3 did not change the degree of inhibition (**Fig. 1h**). We previously showed that degree of inhibition by Rbin-1 is directly related to the fraction of Mdn1 molecules in the MIDAS-docked conformation^34^. Hence, while Mdn1 + Rix1-Crb3, Mdn1_AAA2ΔH2i_, and Mdn1_E1757K_ display indistinguishable activated ATPase rates, Mdn1_E1757K_ is unique as the only construct that can achieve complete MIDAS docking.

### Rix1-Crb3 binds to all Mdn1 constructs with a AAA2 helix 2 insertion

To characterize the binding of Rix1-Crb3 to Mdn1, we turned to mass photometry, a single-molecule method for measuring the molecular weights of native proteins and complexes^39–41^. Recombinant Mdn1 generated a single, monodisperse peak in the histogram of measured molecular weights, with a center within error of the theoretical molecular weight of 542 kDa (**Fig. 2a**). Recombinant Rix1-Crb3 generated two peaks, with centers near the theoretical molecular weights of dimers and tetramers, 148 and 296 kDa, respectively (**Fig. 2b**). This result indicated that formation of the Rix1-Crb3 tetramer is dynamic, and that the complex begins to dissociate at the experimental concentration (12 nM). Combining Mdn1 with Rix1-Crb3 at an equimolar ratio (200 nM) for 10 minutes before rapidly diluting to 12 nM during measurement, we measured five peaks (**Fig. 2c**) including two new peaks matching the theoretical molecular weights of Mdn1 bound to Rix1-Crb3 dimers and tetramers at 690 and 838 kDa, respectively. By counting the number of molecules in the two bound peaks and dividing by the number of molecules in all peaks containing Mdn1, we determined that 48.8 ± 4.4% of Mdn1 was in the bound state. This value closely matches the theoretical fraction bound of 51.7% calculated using the Morrison tight binding equation^42^, 200 nM of each Mdn1 and Rix1-Crb3, and using the K_1/2_ from ATPase of 90 nM (**Fig. 1f**).

**Figure 2.**
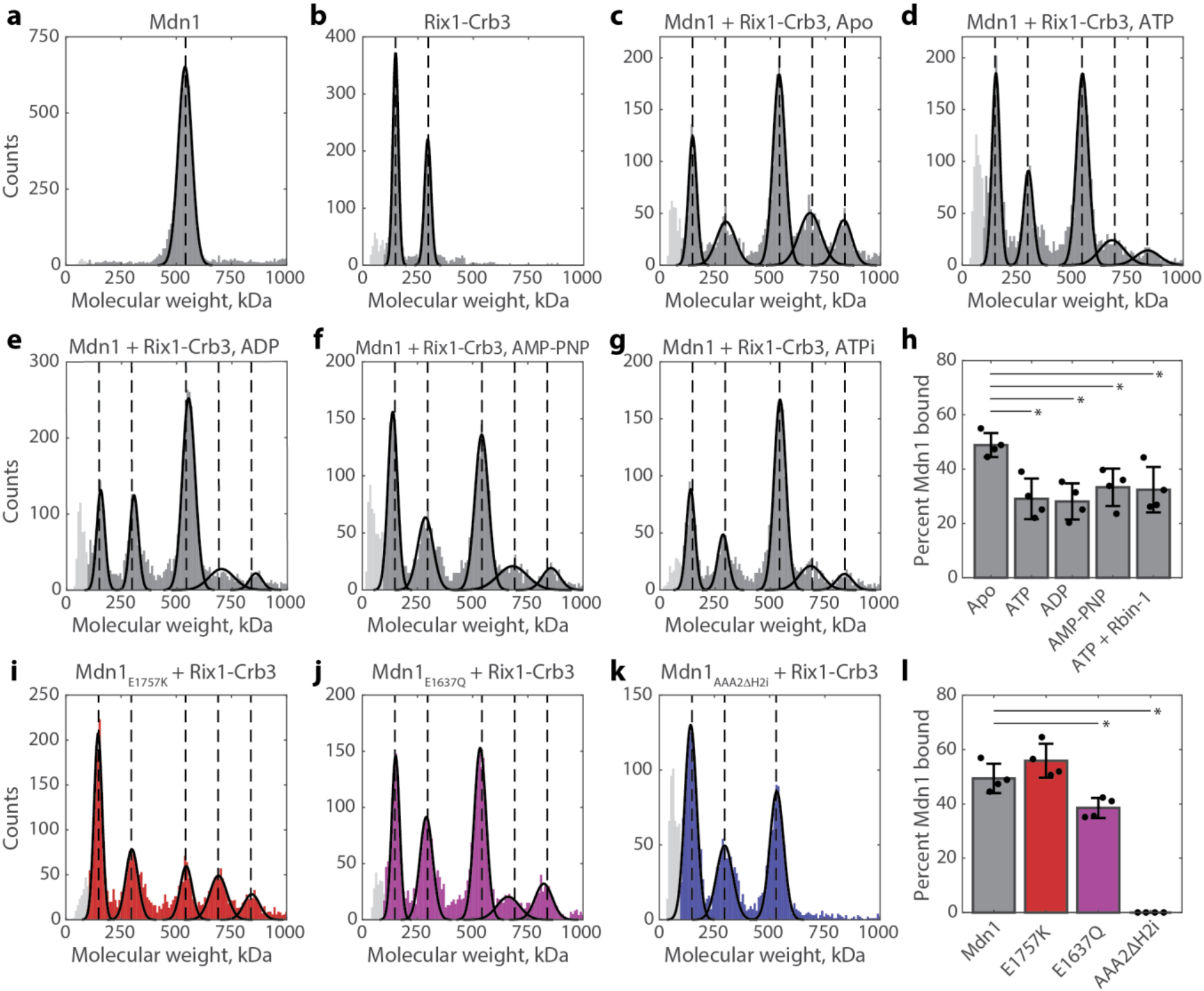
Direct measurement of Mdn1 binding to Rix1-Crb3. (a-g) Example mass photometry data for Mdn1 (fitted Gaussian at 540±31 kDa, mean ± SD, N=5626 counts), Rix1-Crb3 (fitted Gaussians at 148±12.7 kDa, N=1317 and 294±15.2 kDa, N=935), Mdn1 with Rix1-Crb3 and no nucleotide (fitted Gaussians at 148±18.9 kDa, N=654; 299±43 kDa, N=502; 540±28 kDa, N=1433; 680±50 kDa, N=701; and 833±37 kDa, N=447), Mdn1 with Rix1-Crb3 and 1 mM ATP (fitted Gaussians at 152±17.9 kDa, N=923; 299±22 kDa, N=558; 544±27 kDa, N=1389; 678±57 kDa, N=383; and 840±54 kDa, N=214), Mdn1 with Rix1-Crb3 and 1 mM ADP (fitted Gaussians at 155±18.5 kDa, N=678; 306±19.5 kDa, N=677; 554±29 kDa, N=2035; 702±57 kDa, N=346; and 857±29 kDa, N=175), Mdn1 with Rix1-Crb3 and 1 mM AMP-PNP (fitted Gaussians at 138±22 kDa, N=956; 286±35 kDa, N=620; 541±31 kDa, N=1175; 681±67 kDa, N=389; and 855±40 kDa, N=214), and Mdn1 with Rix1-Crb3, 1 mM ATP, and 1 µM Rbin-1 (fitted Gaussians at 139±19.6 kDa, N=482; 286±24 kDa, N=325; 544±27 kDa, N=1254; 683±52 kDa, N=305; and 836±36 kDa, N=141). Dotted lines represent the expected molecular weights of Mdn1 (542 kDa), Rix1-Crb3 dimer (148 kDa), Rix1-Crb3 tetramer (296 kDa), Mdn1 + Rix1-Crb3 dimer (690 kDa), and Mdn1 + Rix1-Crb3 tetramer (838 kDa). Light gray denotes a buffer peak. (h) Percent Mdn1 bound to Rix1-Crb3 (mean ± SD, from N=4 independent experiments). Stars denote significant differences (p<0.05) from a one-way ANOVA with Tukey’s multiple-comparison test. (i-k) Example mass photometry data for Mdn1 mutants mixed with Rix1-Crb3 in the apo state. Fitted Gaussians at 146±18.4 kDa (N=1063), 299±28 kDa (N=611), 545±27 kDa (N=449), 691±39 kDa (N=532), and 842±36 kDa (N=284) for Mdn1_E1757K_; at 151±18.0 kDa (N=731), 290±29 kDa (N=739), 534±27 kDa (N=1150), 661±51 kDa (N=290), and 822±39 kDa (N=348) for Mdn1_E1637Q_; and at 142±27 kDa (N=978), 294±37 kDa (N=510), and 532±31 kDa (N=740) for Mdn1_AAA2ΔH2i_. For Mdn1_AAA2ΔH2i_ the expected molecular weight is 529 kDa. (l) Percent Mdn1 bound to Rix1-Crb3 (mean ± SD, N=4 independent experiments). Stars denote significant differences (p<0.05) from a one-way ANOVA with Tukey’s multiple-comparison test.

To determine how ATP binding and hydrolysis influences the allosteric interaction between Mdn1 and Rix1-Crb3, we repeated the binding assay in the presence of ATP, ADP, non-hydrolyzable ATP analog AMP-PNP, or ATP plus the noncompetive^34^ inhibitor Rbin-1 (**Fig. 2d-g**; additional examples in **Fig. S2**). The same five peaks were measured in each sample, and the fraction of Mdn1 bound was calculated as above. We found that each nucleotide condition tested led to a diminished bound fraction (**Fig. 2h**). These results indicate that nucleotide binding induces the dissociation of Mdn1 from Rix1-Crb3, even in the absence of hydrolysis.

Mutant construct were next measured to test if their lack of ATPase activation by Rix1-Crb3 was due to a simple lack of binding. Mdn1_E1757K_ and Mdn1_E1637Q_ each bound to Rix1-Crb3, displaying five measurable peaks including at 690 and 838 kDa (**Fig. 2i, j, Fig**. **S3**). Mdn1_AAA2ΔH2i_ only showed three peaks, matching the theoretical molecular weights of the input species, consistent with the expected lack of binding (**Fig. 2k**, **Fig. S3**). The fraction bound for Mdn1_E1757K_ was not significantly different than wild-type, and Mdn1_E1637Q_ showed a lower but substantial fraction bound (**Fig. 2l**). The fact that Mdn_E1757K_ and Mdn1_E1637Q_ bind to Rix1-Crb3 (**Fig. 2i-l**) but do not respond to Rix1-Crb3 in the ATPase assay (**Fig. 1f**) reinforces that the end result of Rix1-Crb3 binding to Mdn1 is closure and activation of AAA5.

### ATPase activation and MIDAS docking are uncoupled for Mdn1 but coupled for Mdn1_E1757K_

To investigate the coupling between activated ATPase rates and MIDAS docking onto the AAA ring, we generated C-terminal truncation versions of our Mdn1 constructs that exclude the D/E-rich region and MIDAS domain (Mdn1-ΔC constructs, **Fig. 3a**). We also generated the MIDAS domain as a separate protein, including a mutant termed MIDAS-ΔLoop which is unable to bind to Mdn1-ΔC^34^. The ATPase rates as a function of ATP concentration showed both similarities and differences to the full-length constructs (**Fig. 3b**). Mdn1-ΔC displayed a k_cat_ of 1.7 ± 0.3 s^-1^ and a K_M_ of 0.44 ± 0.27 µM, similar to full-length Mdn1. Mdn1_AAA2ΔH2i_-ΔC displayed a k_cat_ of 2.7 ± 0.3 s^-1^ and a K_M_ of 0.26 ± 0.10 µM, also matching its full-length equivalent. Interestingly, whereas Mdn1_E1757K_ showed enhanced ATPase activity, Mdn1_E1757K_-ΔC showed diminished ATP activity similar to the Walker B mutant Mdn1_E1637Q_-ΔC, with k_cat_ values of 0.14 ± 0.04 s^-1^ and 0.28 ± 0.06 s^-1^, and K_M_ values of 0.07 ± 0.07 µM and 0.26 ± 0.10 µM, respectively.

**Figure 3.**
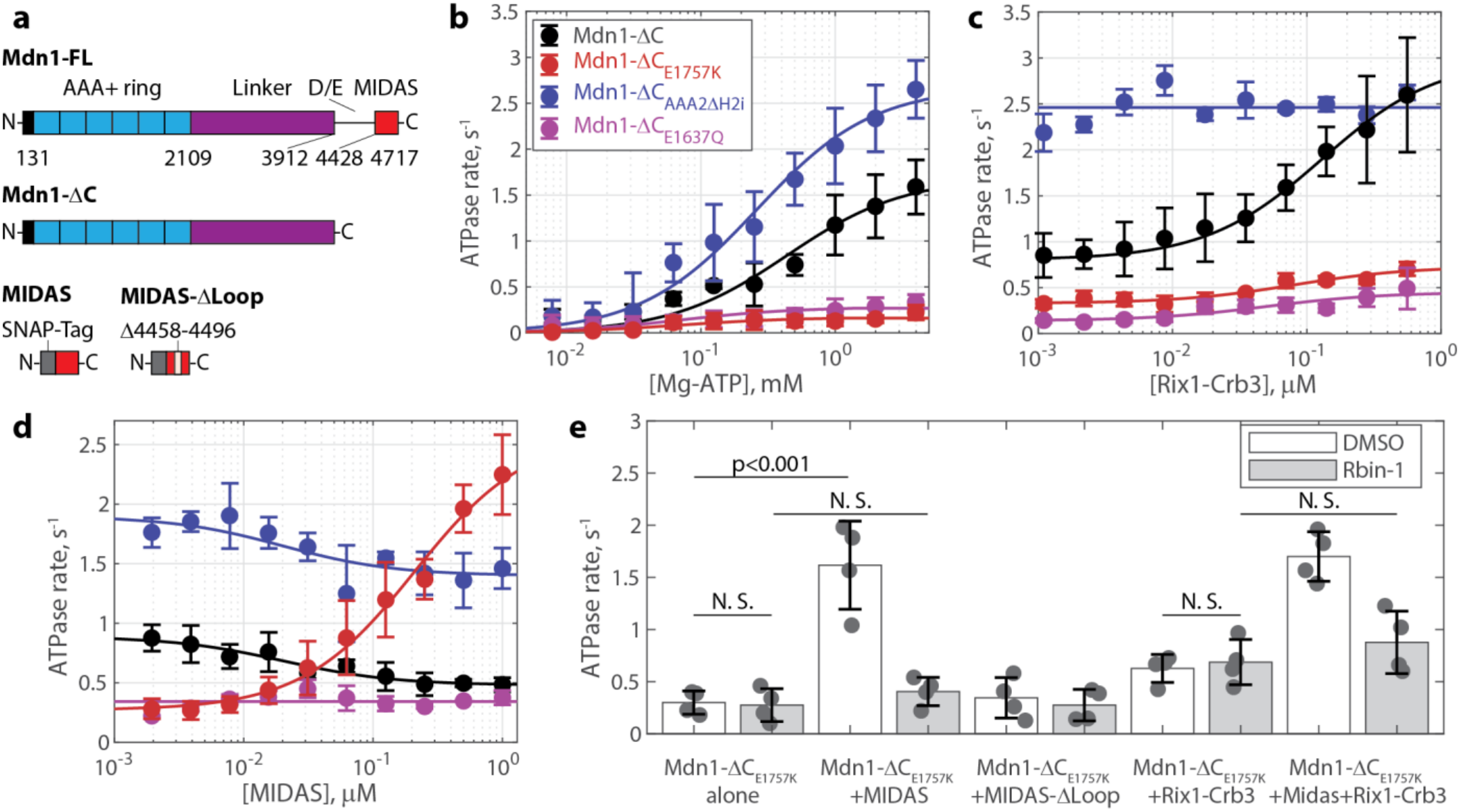
ATPase activation and MIDAS docking are uncoupled for Mdn1 but coupled for Mdn1_E1757K_. (a) Domain diagrams of Mdn1 displaying truncation constructs. (b) The ATPase rate of four Mdn1-ΔC constructs as a function of Mg-ATP concentration. Data shown as mean ± SD for N=4 repeats using at least 3 unique preparations of each construct. Solid lines show Michael-Menten fits. (c) The ATPase rate of four Mdn1-ΔC constructs as a function of Rix1-Crb3 tetramer concentration (1 mM Mg-ATP). Color code matches panel b. Data shown as mean ± SD for N=4 repeats for Mdn1-ΔC and N=3 for mutants, all using at least 2 unique preparations of each Mdn1 and Rix1-Crb3. Solid lines show fit to a sigmoidal dose response curve for all constructs except Mdn1-ΔC_AAA2ΔH2i_, where the average value is displayed. (d) The ATPase rate of four Mdn1-ΔC constructs as a function of MIDAS concentration (1 mM Mg-ATP). Color code matches panel b. Data shown as mean ± SD for N=3 (Mdn1-ΔC and Mdn1-ΔC_AAA2ΔH2i_) or N=4 (Mdn1-ΔC_E1757K_ and Mdn1-ΔC_E1637Q_), all using at least 2 unique preparations of each Mdn1 and MIDAS. Solid lines show fit to a sigmoidal dose response curve for all constructs except Mdn1-ΔC_E1637Q_, where the average value is displayed. (e) The ATPase rate of Mdn1-ΔC_E1757K_ alone, with MIDAS (1 µM), with MIDAS-ΔLoop (1 µM), with Rix1-Crb3 (0.56 µM), or with both MIDAS and Rix1-Crb3 added. All conditions were run in both DMSO and with Rbin-1 (10 µM). Data shown as mean ± SD (with each measurement shown as a dot) for N=4 repeats using at least 2 unique preparations of each recombinant protein involved. Statistical significance was assessed via a two-way ANOVA with a post hoc Bonferroni correction adjusting for all 45 pairwise combinations (**Fig. S4**).

The impact of Rix1-Crb3 on the ATPase activity of the truncation alleles was also measured (**Fig. 3c**). Mdn1-ΔC was activated by Rix1-Crb3, with a top value of 3.0 ± 0.2 s^-1^, a bottom value of 0.86 ± 0.06 s^-1^, and a K_1/2_ of 0.13 ± 0.04 µM, similar to full-length Mdn1. Mdn1_AAA2ΔH2i_-ΔC did not respond to Rix1-Crb3, similar to its full-length equivalent. Mdn1_E1757K_-ΔC and Mdn1_E1637Q_-ΔC showed marginal responses to Rix1-Crb3, with top values of of 0.73 ± 0.15 s^-1^ and 0.45 ± 0.13 s^-1^, bottom values of 0.33 ± 0.06 s^-1^ and 0.14 ± 0.09 s^-1^, and K_1/2_ values of 0.08 ± 0.11 µM and 0.05 ± 0.09 µM, respectively. Overall, these results show that MIDAS docking is not required for allosteric activation of Mdn1 by Rix1-Crb3 as long as the AAA5 domain is intact.

Previously, we showed that MIDAS protein can promiscuously interact with Mdn1-ΔC in trans^34^. Therefore, we measured the effect of MIDAS docking on ATPase activity by measuring the response of our Mdn1-ΔC constructs to MIDAS protein (**Fig. 3d**). Mdn1-ΔC and Mdn1_AAA2ΔH2i_-ΔC displayed mild inhibition by MIDAS, with top values of 0.89 ± 0.12 s^-1^ and 1.9 ± 0.3 s^-1^, bottom values of 0.48 ± 0.07 s^-1^ and 1.4 ± 0.2 s^-1^, and K_1/2_ values of 0.02 ± 0.02 µM and 0.02 ± 0.06 µM, respectively. Mdn1_E1637Q_-ΔC did not respond to MIDAS. Mdn1_E1757K_-ΔC was activated by MIDAS, with a top value of 2.6 ± 0.4 s^-1^, a bottom value of 0.27 ± 0.11 s^-1^, and a K_1/2_ of 0.21 ± 0.10 µM. This activation top value matched the maximal rate of full-length Mdn1_E1757K_. A null binding mutant of MIDAS could not activate Mdn1_E1757K_-ΔC, and simultaneous addition of MIDAS and Rix1-Crb3 did not lead to further activation of Mdn1_E1757K_-ΔC (**Fig. 3e**, **S4**). Furthermore, only the MIDAS-activated ATPase activity could be inhibited by Rbin-1, consistent with Rbin-1 inhibition serving as a proxy readout of MIDAS docking. Overall, these results show that AAA5 ATPase activation and MIDAS docking are independent processes in wild-type Mdn1, but that these processes become coupled in Mdn1_E1757K_.

### Mdn1 ATPase activation is associated with a powerstroke-like motion of the linker domain

Negative-stain electron microscopy (NSEM) was used to identify nucleotide-dependent structural changes in Mdn1 associated with ATPase activation (**Fig. 1d**). Given the large size of Mdn1, the ∼25Å resolution single particle 3D reconstructions afforded by this method are sufficient to differentiate the AAA ring from the linker domain, measure the angles between the AAA ring and linker domain, and determine if the MIDAS domain is stably docked onto the AAA ring^26,34,36^. Mdn1, Mdn1_AAA2ΔH2i_, and Mdn1_E1757K_ were imaged in each the no nucleotide (apo), AMP-PNP, and ATP + Rbin-1 states (**Fig. 4a-c**, **S5-6**, **Table S1**). For each condition, conformations were separated by 3D classification of a single sample, and all maps were rendered at a comparable contour level. We defined a coordinate system for the relative angle of the linker to ring in 1) the MIDAS-directed axis, in which 0° is where the linker would touch the MIDAS domain, 90° is erect and orthogonal to the ring, and 180° is where the linker is in-plane with the ring but leaning away from it; 2) the Rix1-directed axis, in which 0° is where the linker lays in plane with the ring towards the AAA4-5 side away from Rix1, 90° is erect and orthogonal to the ring, and 180° is where the linker lays in plane with the ring towards the AAA1-2 side close to Rix1 (**Fig. 4d**, **S5e**).

**Figure 4.**
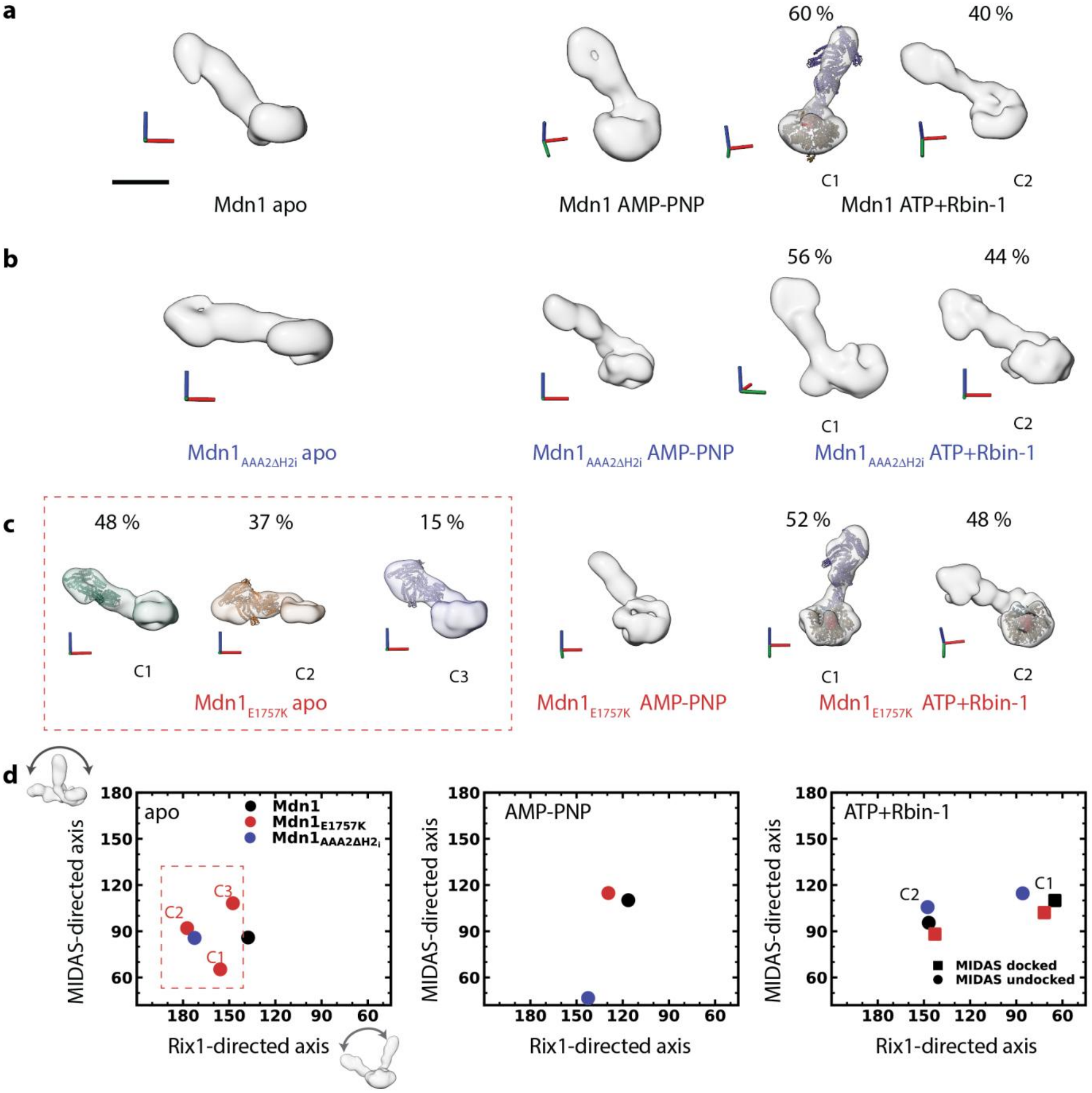
Mdn1 activation leads to a powerstroke-like motion of the linker domain. (a-c) Negative-stain EM 3D reconstructions of Mdn1, Mdn1_AAA2ΔH2i_, and Mdn1_E1757K_ incubated with each no nucleotide (apo), 1 mM AMP-PNP, or 1 mM ATP plus 1 µM Rbin-1. C1-C3 label identified classes, with percentages of particles assigned to each class after heterogeneous refinement. Data collection and processing statistics are given in **Table S1**. For Mdn1_E1757K_ apo classes, the Mdn1 linker region cryoEM model (PDB 6OR6) is rigid-body fitted to highlight twisting of the linker. In classes where MIDAS density is present the docked position on the AAA ring, the Mdn1 with ATP and Rbin-1 CryoEM model (PDB 6ORB) is rigid-body fitted into the map. XYZ axes inset show relative rotations of the 3D reconstructions, not the linker axes. Scale bar, 10 nm. (d) Linker orientation of each class in (a–c), measured on ring-aligned maps as angles along the MIDAS-directed axis and the Rix1-directed axis. Diagrams next to the axis titles display a rotation of the linker along that axis. In both axes, 90° means the linker is erect and orthogonal to the ring and counterclockwise motion in the diagram represents an increase in angle. Circles and squares denote absence and presence of MIDAS density at the docked site, respectively. Class labels correspond to panels a-c. The red dashed box marks the apo Mdn1_E1757K_ classes highlighted in panel c.

Mdn1 in the apo state presented as a single class with erect linker, ∼135° and 90° in the Rix1- and MIDAS-directed axes, respectively (**Fig. 4a, d**). Addition of AMP-PNP did not lead to a significant conformational change, consistent with previous experiments^25,36^. Addition of Rbin-1 led to a major class (60%) with the linker domain at 110° in the MIDAS-directed axis and with the MIDAS domain docked. The solved cryoEM model of Mdn1 in this state rigidly fit into our density, with the ∼10° deviation from the previously-reported 120° MIDAS-directed linker angle representing our degree of error in measurement^25^. One limitation of the NSEM method is that we cannot unambiguously select the handedness of our 3D reconstructions. Hence, our measurements in the Rix1-directed axis may be correct in magnitude but inverted in direction. We selected the same handedness for all 3D reconstructions based off the best fit of Mdn1 with ATP+Rbin-1 to the solved cryoEM model (**Fig. S5f**).

Mdn1_AAA2ΔH2i_ in the apo state presented as a single class with the linker at ∼90° in the MIDAS-directed axis, but reconfigured to ∼180° in the Rix1-directed axis (**Fig. 4b, d**). This full extension in the Rix1-directed axis is unique from any previously-solved 3D conformation of Mdn1, and may represent a conformational change that is part of the Mdn1 powerstroke mechanism. Addition of AMP-PNP led to one class with the linker at ∼140° and 50° in the Rix1- and MIDAS-directed axes, respectively; slightly rotated toward both MIDAS and Rix1 relative to wild-type Mdn1. Addition of ATP+Rbin-1 led to two classes with linker angles that matched Mdn1 but lacked MIDAS docking; additional densities detected below and on top of the AAA ring were not readily explained by rigid body fitting of existing Mdn1 or Rea1 models.

Mdn1_E1757K_ in the apo state presented as three unique classes with high angles in Rix1-directed axis approaching 180° (**Fig. 4c, d** red box). Class 1, representing 48% of the particles, displayed a linker that leaned towards both Rix1 and MIDAS, similar to Mdn1_AAA2ΔH2i_ in the AMP-PNP state. Class 2, representing 37% of the particles, closely matched the linker angles of Mdn1_AAA2ΔH2i_ in the apo state, the candidate powerstroke conformation. Class 3, representing 15% of the particles, closely matched the linker angles of Mdn1 or Mdn1_AAA2ΔH2i_ in the undocked ATP + Rbin-1 state. Hence, Mdn1_E1757K_ can transition between the major conformations other than a fully erect linker in the absence of nucleotide. In addition to the linker angles, the three classes displayed ∼45° twisting of the hook-shaped linker domain as supported by rigid body fitting (**Fig. 4c, S6e, f**). Hence, Rix1-directed rocking and simultaneous twisting of the linker domain are likely core conformational changes in the powerstroke mechanism. Addition of AMP-PNP or ATP+Rbin-1 led to classes closely resembling Mdn1 in linker angles, but Rbin-1 led to docking in all classes for this construct (**Fig. 4c, d**). Interestingly, the fraction of molecules docked for Mdn1 and Mdn1_E1757K_ closely matched the maximal extent of inhibition by Rbin-1 in the ATPase assay (**Fig. 1g**). Only Mdn1_E1757K_ could both produce a powerstroke-like conformation and completely dock its MIDAS domain, a noted requirement for transmitting any powerstroke to Rsa4/Ytm1.

### Flexible Rix1-Crb3 binding drives Mdn1 linker rearrangement

NSEM also revealed the overall structural changes in Mdn1 associated with Rix1-Crb3 binding. We focused on the nucleotide free (apo) state, as nucleotide binding drives dissociation of the complex (**Fig. 2h**). Mdn1 (425 nM) and Rix1-Crb3 at (600 nM) were mixed on ice for ∼30 min, then rapidly diluted twentyfold, deposited onto grids, and stained for NSEM analysis. Raw micrographs showcased particles matching the shape of Mdn1 or Rix1-Crb3, as well as particles where Mdn1 and Rix1-Crb3 appeared bound (**Fig. 5a**). 2D classification sorted the particles into three sets of classes. The first set of 2D classes were readily identified as Rix1-Crb3 alone (**Fig. 5b**). Isolating these 2D classes and performing 3D reconstruction on them led to a density that closely matched the known model of a Rix1-Crb3 heterotetramer from the CryoEM structure of the entire pre-60S^37^ (**Fig. 5c**). The second set of 2D classes had obvious signal for both Mdn1 and Rix1-Crb3 present (**Fig. 5d**). These 2D classes came from ∼12.6% of the total number of Mdn1-containing particles. The relative positions of Mdn1 and Rix1-Crb3 did not appear stereotyped in these classes, and 3D reconstruction failed altogether. Hence, binding between Mdn1 and Rix1-Crb3 is flexible, with the two molecules able to explore multiple different configurations. This contrasts Mdn1 binding to Rix1-Crb3 in the pre-60S, where the Rix1-Crb3 position is held firmly by its other connections to the pre-60S.

**Figure 5.**
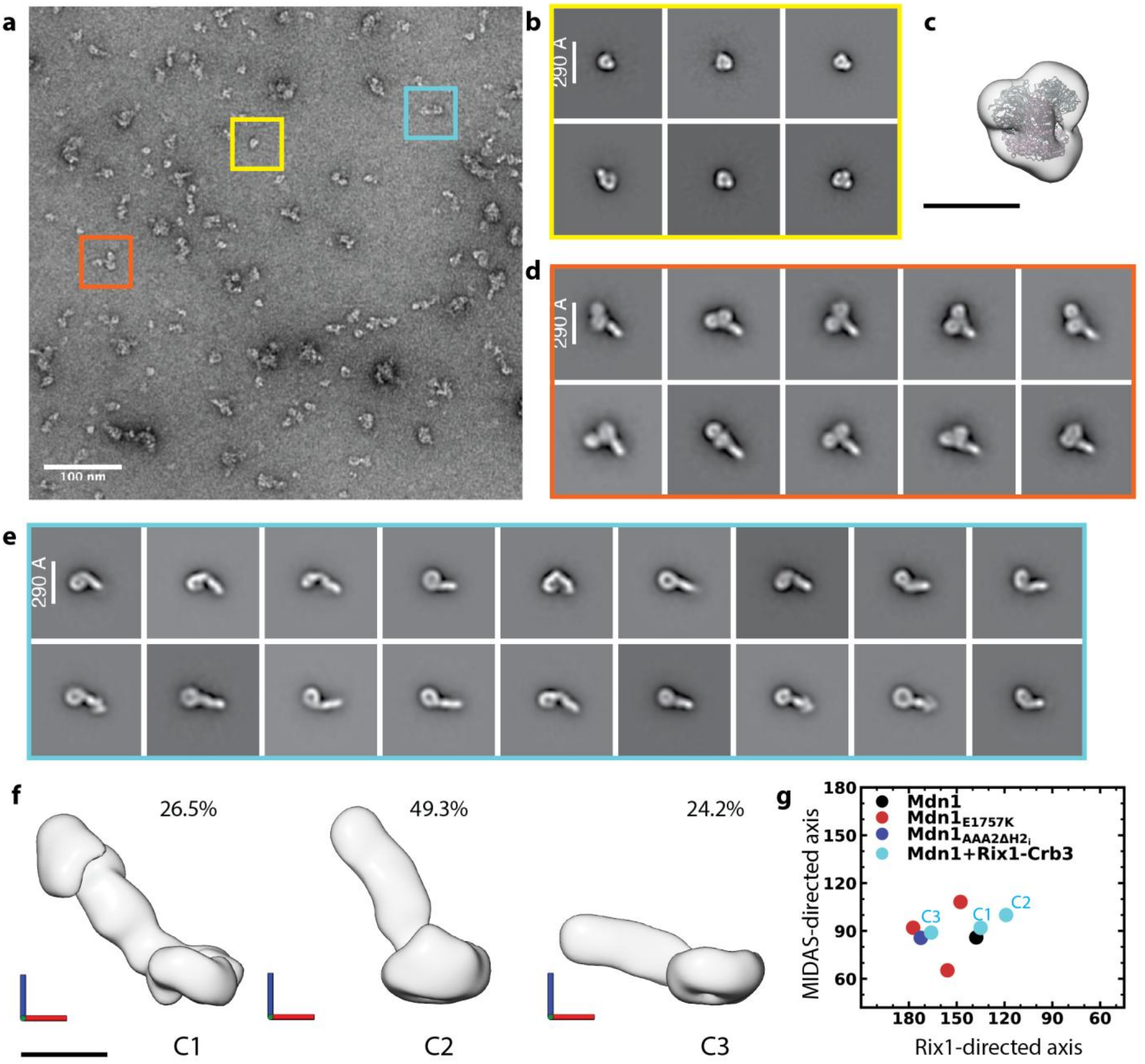
Flexible Rix1-Crb3 binding drives Mdn1 linker rearrangement in the Rix1-directed axis. (a) Representative negative-stain micrograph of Mdn1 + Rix1 in the no nucleotide state. Boxes mark example particles of the three types analyzed: Rix1 (yellow), candidate Mdn1–Rix1-Crb3 bound (orange), and Mdn1 (cyan). Scale bar, 100 nm. (b) All 2D class averages of Rix1-Crb3 particles. Total number of particles, 23,697. Scale bar, 290 Å. (c) 3D reconstruction of Rix1-Crb3 with the model PDB 6YLE rigid-body fitted into the density. Scale bar, 10 nm. (d) All 2D class averages where Mdn1 and Rix1-Crb3 appear bound. 3D reconstruction from these particles was not successful. Total number of particles, 3,859. Scale bar, 290 Å. (e) All 2D class averages of Mdn1 where Rix1-Crb3 is not visible. Note that lack of Rix1-Crb3 signal in these classes does not necessarily mean that Rix1-Crb3 is not bound. Total number particles, 26,880. Scale bar, 290 Å. (f) 3D reconstructions from the 2D classes shown in panel e. The coordinate axes next to each map show its orientation. Percentages shown above each class are relative to the number of particles in 2D classes from panel e. Scale bar, 10 nm. (g) The linker angles of Mdn1, Mdn1_AAA2ΔH2i_, Mdn1_E1757K_, and Mdn1 + Rix1-Crb3 in the no nucleotide state.

The third set of 2D classes lacked an obvious signal for Rix1-Crb3 (**Fig. 5e**). Isolation of these classes does not necessarily mean excluding Mdn1 particles with Rix1-Crb3 bound, as flexibly-bound molecules may average out during the 2D classification process. Additionally, our analysis of the complex by mass photometry showed that Rix1 itself dissociates into smaller dimers that can still bind to Mdn1 (**Fig. 2b-c**); these dimers may be too small to visualize by NSEM. Performing 3D reconstruction led to three different classes of Mdn1 (**Fig. 5f**). Each class had a unique linker angle, with class 3 representing the candidate powerstroke conformation with its linker bent to ∼180° in the Rix1-directed axis. These classes were compared to classes for our different Mdn1 constructs solved in the apo state in isolation (**Fig. 4**, **5g**). Classes 1 and 2 closely matched Mdn1 alone in the apo state. Class 3 closely matched Mdn1_AAA2ΔH2i_ and Mdn1_E1757K_ in the apo state (**Fig. 5g**). Given that Mdn1 alone has never presented with its linker bent 180° in the Rix1-directed axis either by us (**Fig. 4a**) or any other group^25,26,36,37^, we conclude that Mdn1 is likely bound to Rix1-Crb3 in the particles making up this class. Review of example raw particles from class 3 supports this conclusion (**Fig S7**). The number of particles in class 3, as well as in 2D classes where Rix1-Crb3 signal is evident represent 33.7% of all Mdn1 particles – a lower fraction bound than that measured by mass photometry **(Fig. 2h**). Overall, our NSEM analysis supports Rix1-Crb3 binding to Mdn1 drives a conformational change where the linker rocks in the Rix1-directed axis.

### Mdn1_E1757K_ does not alter ribosome maturation rates *in vivo*

Our biochemical assays indicate that Mdn1_E1757K_ is activated even when not bound to Rix1 (**Fig. 1d-f**), undergoes powerstroke-like motions, can fully dock its MIDAS domain (**Fig. 3d**, **4c**), and is sensitized to Rbin-1 (**Fig. 1g**, **3e**). To investigate the consequences of these dysregulated activities *in vivo*, we turned to a strain of *S. pombe* with the E1757K mutation at the genomic locus (see methods). We first measured growth rate in rich media (**Fig. 6a**). The doubling time of the Mdn1_E1757K_ strain was considerably slower than the wild-type counterpart (3.0 ± 0.1 hr versus 2.2 ± 0.1 hr). We next evaluated growth in the presence of Rbin-1 relative to a DMSO vehicle control (**Fig. 6b**). Both the Mdn1_E1757K_ strain and wild-type counterpart displayed hyperbolic growth inhibition curves, with GI50 values of 7.5 ± 1.0 nM and 7.4 ± 1.2 nM and bottom values of 7.9 ± 1.0% and 8.6 ± 2.5%, respectively. Hence, the E1757K mutation slows growth, but does not alter Rbin-1 sensitivity *in vivo*. These data reinforce the notion that Mdn1_E1757K_ performs all essential functions of Mdn1 and can form the Rbin-1 sensitive conformation similarly to wild-type Mdn1.

**Figure 6.**
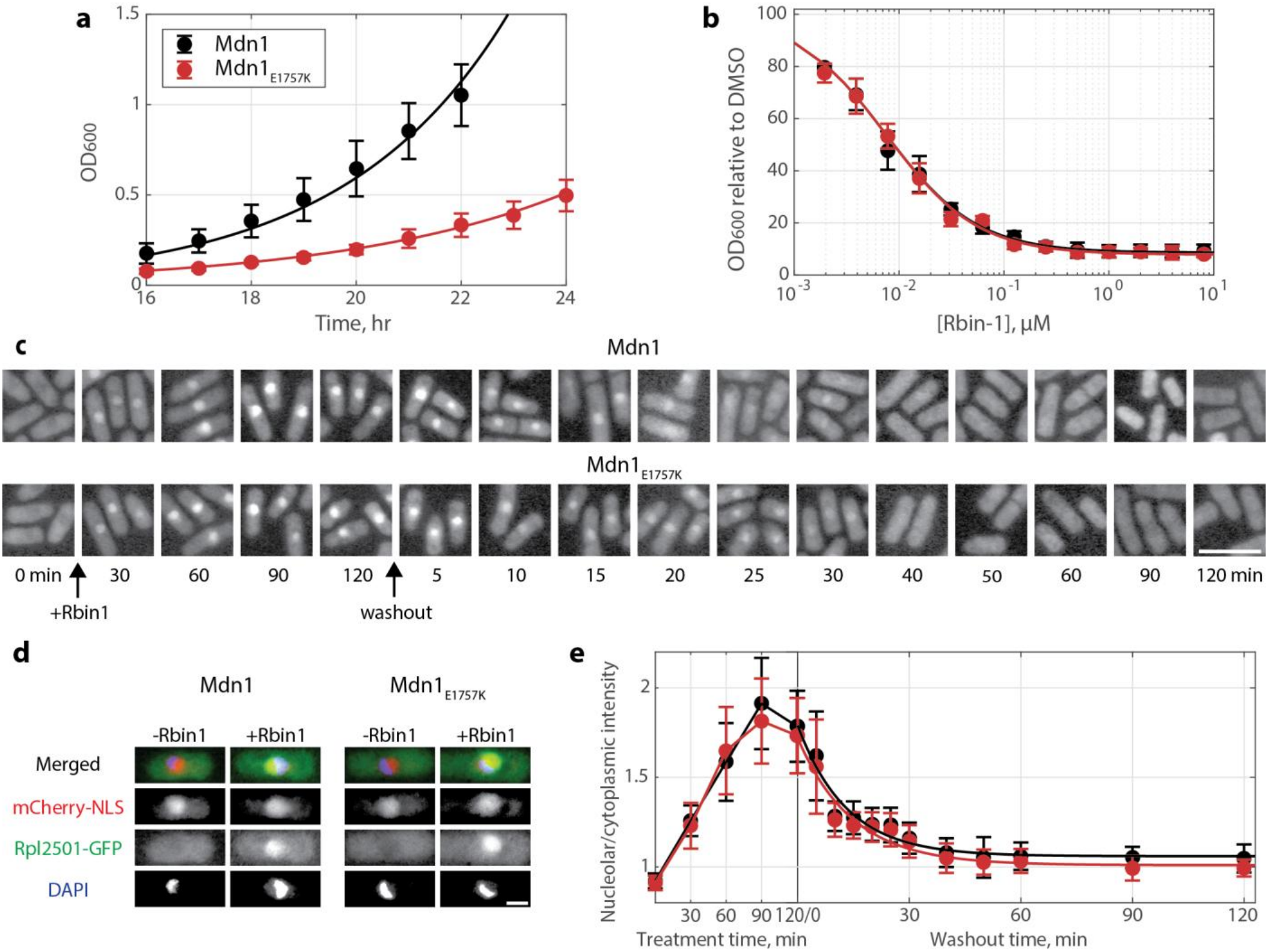
Mdn1 and Mdn1_E1757K_ mature ribosomes at the same rate *in vivo*. (a) Growth curves of *S. pombe* strains KJM02 (wild-type Mdn1) and KJM03 (Mdn1_E1757K_). OD600 was measured hourly starting 16 hours after back dilution. Values reported as the mean ± SD of three biological replicates. Solid lines show fits to an exponential growth curve. (b) Percent growth of *S. pombe* strains KJM02 (wild-type Mdn1) and KJM03 (Mdn1_E1757K_) in the presence of Rbin-1 relative to DMSO. OD600 values for Rbin-1 treated cultures were obtained when parallel cultures treated with DMSO reached ∼1. Data reported as mean ± SD from N = 3 biological replicates. Solid lines show fits to a hyperbolic dose-response curve. (c) Representative time course images of Rpl2501-sfGFP localization in strains KJM16 (wild-type Mdn1) and KJM17 (Mdn1_E1757K_). Rbin-1 (1 µM) was added at time = 0 and washed out 120 minutes later. Scale bar 10 µm. (d) Representative images of cells before and after treatment with 1 µM Rbin-1 for 120 minutes. Scale bar 2 µm. (e) Quantification of nucleolar to cytoplasmic fluorescence intensity ratio of Rpl2501-sfGFP in KJM16 (wild-type, black) KJM17 (Mdn1_E1757K_, red) strains, reported as a mean ± SD from N = 90 cells pooled from 3 biological replicates. Solid lines during the treatment phase connect the data points, and solid lines during the washout phase show fits to a single exponential decay.

We next sought to determine if the slow growth of the Mdn1_E1757K_ mutant is associated with decreased rates of ribosome maturation. To measure this, we used an established ribosome export assay that monitors the cellular distribution of assembling or assembled ribosomes with sfGFP-tagged ribosome-associated protein RPL2501^33^. Expression of an mCherry-tagged nuclear localization signal identified the nucleoplasm and DAPI-staining identified the crescent-shaped genomic DNA mass. Mid-log cultures of the Mdn1_E1757K_ mutant and wild-type counterpart were treated with 1 µM Rbin-1 and fixed after 30-minute intervals (**Fig. 6c-e**). In both strains, the sfGFP signal was initially broadly distributed throughout the cell but became enriched in the nucleolus after treatment (**Fig. 6d**). This result is consistent with nucleolar accumulation of nascent pre-60S particles stalled at the first Mdn1-driven step of maturation: removal of Ytm1^4,5,33^. Accumulation occurred at similar rates and magnitude for wild-type and Mdn_E1757K_ strains.

We next washed out the Rbin-1 and fixed cells at timed intervals thereafter (**Fig. 6c, e**). We found that nucleolar enrichment of sfGFP in both strains decreased and could be fitted to single exponential decay curves with similar decay constants (13.1 ± 4.4 min and 14.6 ± 4.9 min for wt and mutant, respectively) (**Fig. 6e**). Pre-60S export into the cytoplasm begins with Mdn1-driven removal of Ytm1 and includes Mdn1-driven removal of Rsa4 as well as other, Mdn1-independent maturation and export steps. These data are consistent with the E1757K mutation not affecting the rates of Mdn1-driven pre-60S maturation steps. While it is possible that the two Mdn1-driven steps are very fast compared to the Mdn1-independent steps, the data at least shows that the E1757K mutation does not introduce a new rate-limiting step. Thus, slow growth of the Mdn1_E1757K_ strain cannot be explained by a ribosome assembly defect. It may, instead, be due to rapid consumption of ATP by dysregulated Mdn1 that is active even when not bound to pre-60S particles. Taken together, our data suggest that Mdn1_E1757K_ performs similarly to the wild-type motor when bound to the pre-60S *in vivo*, and that its activity in isolation is likely a faithful reporter of how Mdn1 acts when it is in the process of maturing ribosomes.

## DISCUSSION

This study characterizes the activation mechanism of Mdn1, an essential ATP-powered mechanoenzyme that extracts the protein assembly factors Ytm1 and Rsa4 from pre-60S intermediates to drive ribosome biogenesis. Rix1-Crb3 – a part of the rixosome^38,43–45^ – binds to Mdn1 at the helix 2 insertion of its AAA2 domain and activates the ATP hydrolysis rate. Activation requires an intact AAA5 domain. MIDAS docking onto the AAA ring is required for extraction, but occurs independently of Rix1-Crb3 activation for wild-type Mdn1. Instead, the major structural change associated with activation is an ATP-dependent 90° rocking and simultaneous twisting of the linker domain. Constitutive activation of Mdn1 retards growth but not ribosome assembly *in vivo*, reinforcing the importance of only activating Mdn1 when bound to Rix1 on the pre-60S. These results provide insights into how Mdn1 integrates allosteric binding information to couple activated ATPase rates to conformational changes to mechanochemically extract assembly factors from the pre-60S during ribosome biogenesis.

Our data lead to a model where AAA5-driven rocking and twisting of the linker domain helps drive assembly factor extraction from the pre-60S (**Fig. 7**). Free in solution, Mdn1 is in the autoinhibited state (**Fig. 7a**). Here, the linker is largely in the upright position, and the AAA ring is planar^25,26^. The AAA2 H2i occupies the bottom of the central pore, where it contacts and holds AAA5 in the open state. ATP turnover at AAA5 is likely rate-limiting and sets the basal ATPase rate. The MIDAS domain can dock onto the AAA ring, but doing so creates intramolecular tension in the D/E-rich region, making docking entropically unfavorable and thus transient^32^. When Mdn1 engages with the pre-60S, the MIDAS domain also binds to Rsa4, forming a catch bond that makes use of the intramolecular tension to stably dock. Activation occurs independently of this MIDAS docking process (**Fig. 3**). Allosteric binding of Rix1, itself bound within the pre-60S, to the AAA2 H2i activates Mdn1 (**Fig. 7b**). Binding biases the position of the AAA2 H2i away from the bottom of the pore, which loses its contacts with AAA5 and allows the AAA4 H2i to occupy the pore bottom position^25^. This biasing breaks the rate-limiting step and enables faster closure and ATP turnover at AAA5. AAA5 makes direct contact with the base of the linker domain (**Fig. S1b**)^25^, and turnover at this domain propagates to drive a major structural rearrangement where the linker rocks 90° to become in-plane with the ring, while simultaneously twisting. These conformational shifts are enriched in the activated no-nucleotide state, while the basal and activated AMP-PNP states appear to be identical to each other (**Fig. 4**, **5**). Hence, we propose that transition to the powerstroke-like conformation is driven by the absence or release of nucleotide from AAA5 while its contacts with AAA2 H2i are broken, and that nucleotide binding at AAA5 re-rigidifies the linker back to the upright conformation. This is akin to spring-loaded mechanism (**Fig. 7b**), wherein ATP binding in the activated state loads the spring and transition to the activated apo state releases the spring; the spring would likely remain loaded in all states of the basal cycle.

**Figure 7.**
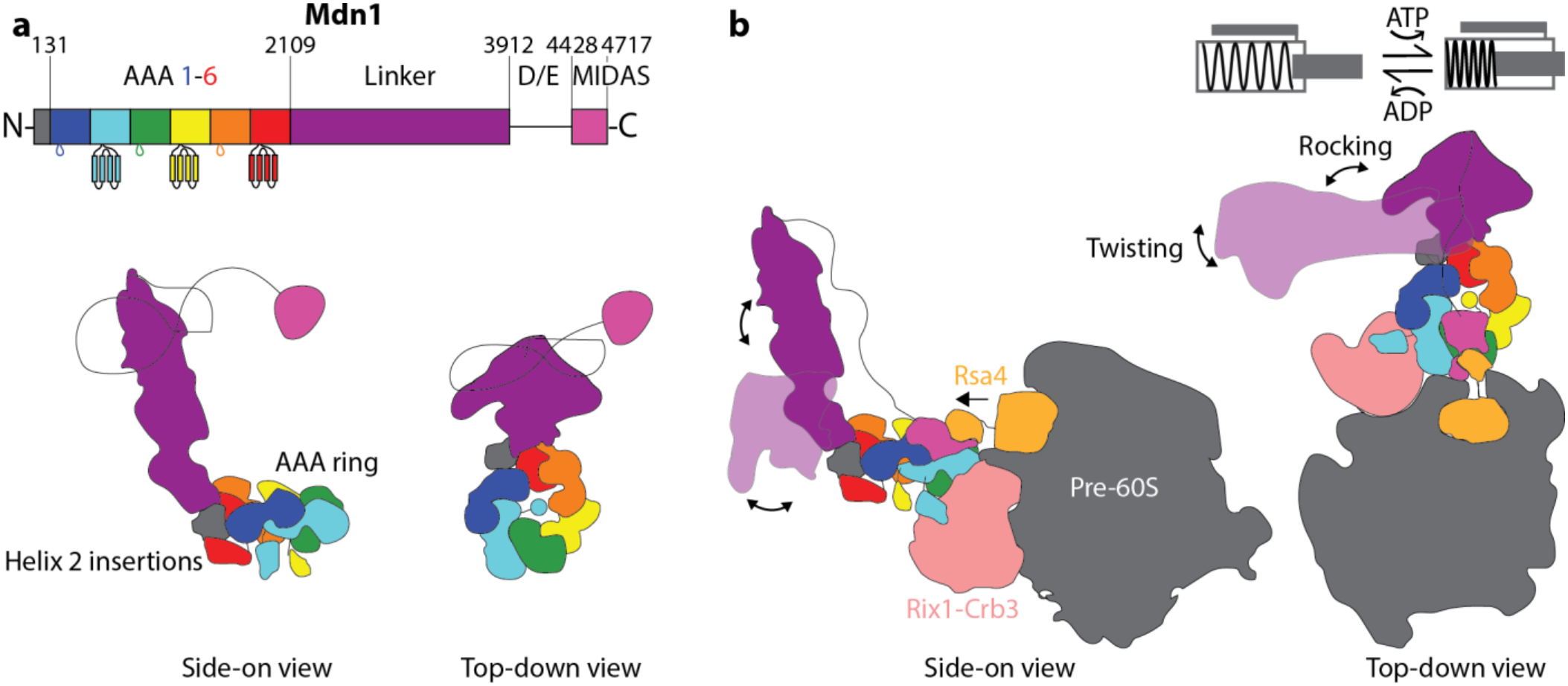
Model for Mdn1 activation. (a) Color-coded domain diagram of *S. pombe* Mdn1. Drawing below shows two views of Mdn1 in the autoinhibited state. The helix 2 insertion of AAA2 occupies the bottom of the AAA ring central pore, making AAA5 closure a rate-limiting step. MIDAS docking is entropically unfavorable due to build up of intramolecular tension along the D/E-rich region. Diagram scaling is approximate. (b) Two views of Mdn1 in the activated state. Initial interaction between MIDAS and Rsa4 builds up intermolecular tension along the D/E-rich region, which promotes docking via a catch bond mechanism independent of Rix1-mediated conformational changes in Mdn1. Mdn1 binds to Rix1 via its AAA2 H2i, enabling the AAA4 H2i to occupy the bottom of the AAA ring central pore. This results in more complete AAA5 closure, and an activated ATPase rate. AAA5 activation promotes rocking of the linker domain in the Rix1-directed axis, orthogonal to the MIDAS docking site, and also promotes twisting of the linker. These activities in turn promote Ytm1/Rsa4 extraction from the pre-60S. Cartoon above shows a spring-loaded mechanism: ATP binding loads the spring, rigidifying the linker to the upright position, and ADP release unloads the spring, allowing the linker to rock and twist.

How is the powerstroke-like conformation of Mdn1 related to Ytm1/Rsa4 extraction? Any force generated by Mdn1 must be transmitted to Ytm1 or Rsa4 via the docked MIDAS domain. One possibility is that the transition to the powerstroke-like conformation changes the distance between the top of the linker domain and the MIDAS domain, increasing molecular tension across the D/E-rich region to pull on the MIDAS domain. This increase in distance could occur due to linker twisting (**Fig. 4c**) or due to overall rotation of the motor. Overall rotation is supported by the flexible binding between Mdn1 and Rix1-Crb3 (**Fig. 5**), which occurs at the end of the long, intrinsically disordered C-terminal region of Rix1^35,43^. The Rsa4 UBL domain is also at the end of a flexible linker^37^. In this case, Mdn1 essentially functions as a nanoscale crane. Another possibility is that the linker top makes direct contact with the MIDAS domain. Recent work on a AAA2 H2i deletion construct of *S. cerevisiae* Mdn1 provided evidence that the top of the linker domain can directly bind to MIDAS domain after ATP binding and hyrolysis^36^. In this case, our data would argue that rocking of the linker in the Rix1-directed axis would confer a powerstroke that directly pulls on an assembly factor via the MIDAS domain. Further work, including single-molecule dynamics measurements, is needed to explore these mechanisms in detail. We base our models on the known recruitment of Mdn1 to the pre-60S to extract Rsa4^37^. While definitive structural data is lacking, current data suggest that Rix1 recruits Mdn1 to extract Ytm1 similarly^45^.

How do the different means of Mdn1 activation compare? We find that Mdn1 + Rix1-Crb3, Mdn1_AAA2ΔH2i_, and Mdn1_E1757K_ all have activated ATPase rates, and all achieve the powerstroke-like conformation (**Fig. 1d**, **5g**). How they get there, however, is different. Wild-type Mdn1 is activated by Rix1-Crb3 binding, which is mimicked by Mdn1_AAA2ΔH2i_. Activation occurs even when the MIDAS domain is not present (**Fig. 3d**), and Rbin-1 inhibition of basal and activated rates is equally partial (**Fig. 1g, h**). Mdn1_E1757K_, on the other hand, replaces the need for Rix1 binding with MIDAS docking to drive activation. Mdn1_E1757K_-ΔC has the same ATPase rate as Mdn1_E1637Q_-ΔC, lower than the basal ATPase rate of Mdn1, indicating that the E1757K mutation by itself renders the AAA5 domain incompetent for ATP hydrolysis (**Fig. 3b**). Mdn1_E1757K_-ΔC is not activated by Rix1-Crb3, indicating that biasing the AAA2 H2i away from the central pore bottom is insufficient to restore competency **(Fig. 3c)**. Addition of the MIDAS domain does, however, fully activate Mdn1_E1757K_-ΔC (**Fig. 3d**). Thus, MIDAS docking -which includes inserting the MIDAS loop through the central pore of the ring^34,37^ - restores the competency of Mdn1_E1757K_ AAA5, enabling activated ATPase and access to the powerstroke-like conformation. The lack of MIDAS density in our Mdn1_E1757K_ in apo and AMP-PNP structures suggests that MIDAS docking must be transient, and may need to reoccur on each ATP turnover of full-length Mdn1_E1757K_. Nonetheless, the mutation must at least partially stabilize MIDAS docking, as only Mdn1_E1757K_ achieves complete ATPase inhibition (**Fig. 1g**) and docks in all NSEM classes (**Fig. 4c**) with Rbin-1. High-resolution CryoEM maps of Mdn1_E1757K_ in the apo and ATP + Rbin-1 states are needed to further explore the molecular details of altered allostery in this mutant.

The Mdn1_E1757K_ mutant was originally isolated in a genetic screen for heterochromatic silencing defects in fission yeast^38^. The screen revealed that the rixosome, a multiprotein complex that includes Mdn1 and Rix1, shuttles RNAses to heterochromatin domains, where they degrade nascent RNA^38,43,44,46^. Our data does not address how the dysregulated ATPase of the Mdn1_E1757K_ mutant interferes with heterochromatic repression. One hypothesis is that Mdn1_E1757K_ shifts the rixosome entirely to ribosomes. Our data argues against this hypothesis. Mdn1_E1757K_ binds Rix1 with wild-type affinity (**Fig. 2l**) and matures ribosomes at rates similar wild-type (**Fig. 6d**). The only notable mutant phenotype we observed is slow growth (**Fig. 6a**), which may be due to non-productive consumption of ATP even when Mdn1_E1757K_ is not bound to pre-60S particles. Future work is needed to determine if Mdn1 participates directly in heterochromatic RNA clearance.

How does the activated ATPase cycle of Mdn1 compare to other AAA mechanoenzymes in the family? Our data argue that Mdn1 divides labor amongst the domains in its AAA ring, with AAA5 acting as the main site for driving a powerstroke-like conformational change. AAA1 and AAA6 lack the intact Walker B motif required for ATP hydrolysis, suggesting a nonenzymatic, likely structural role. Mdn1_E1637Q_, with a defunct AAA5 domain, still hydrolyzes ATP at ∼30% the wild-type basal rate, meaning AAA2-4 must contribute. Indeed, a Walker B mutation in any of AAA2-5 prevents growth in yeast, indicating a role for hydrolysis in each domain for maintaining ribosome biogenesis^33^. However, our data shows that ATP hydrolysis in both the basal and activated states is non-cooperative for ATP (**Fig. 1D**; fits to a Michaelis-Menten model without a Hill coefficient), differentiating it from other AAA mechanoenzymes which display positive cooperativity for ATP^19,47,48^. Hence, unlike most AAA mechanoenzymes, the four active sites in Mdn1 do not obligatorily depend on the nucleotide state of their neighboring AAA to hydrolyze ATP. The exact roles of AAA2-4 are not clear. One possibility is that ATPase in one or more of these domains help stabilize MIDAS docking, perhaps by using a pore loop residue to engage with the MIDAS loop inserted through the central pore. Another possibility is that ATPase in one or more of these domains helps regulate the interaction with Rix1. We find that ATP binding and hydrolysis promotes dissociation of Mdn1 from Rix1-Crb3 (**Fig. 2h**). Indeed, a Walker A mutation in AAA3 leads to a dominant negative no-growth phenotype^35^; a speculative explanation is that this mutant fails to release from Rix1, crowding out the wild-type copy and stalling ribosome biogenesis. The division of labor amongst AAA domains is reminiscent of cytoplasmic dynein, where AAA1 serves as the main ATPase site that drives a powerstroke-like motion, AAA2 can bind but cannot hydrolyze ATP, AAA3-4 play allosteric roles, and AAA5-6 cannot bind ATP^21–23,49^. Further work is needed to delineate the role of each AAA domain in Mdn1.

The Rix1-activated ATPase cycle characterized here helps explain how ATP turnover is coupled to Ytm1/Rsa4 extraction. Further work is needed to explore force generation and the kinetics of the powerstroke. Further work is also needed to explore the related kinetics of extraction, as it is currently unclear if Mdn1 extracts assembly factors after a single round of ATP turnover, or if multiple rounds are required. The activated state is also the ideal druggable state, making Rix1-activated ATPase an ideal screening assay for next-generation Mdn1 inhibitors as anticancer agents. Understanding the conformational dynamics of Mdn1 is core to this process, as well as to understanding the detailed mechanisms of ribosome biogenesis.

## MATERIALS AND METHODS

### Recombinant protein expression and purification

*S. pombe* Mdn1-FL and Mdn1-ΔC (amino acids 1-3,911) were cloned into pFastbac HTC (Thermo Fisher 10584027) with an N-terminal 6x-His tag and prepared as previously reported^25,33,34^. Point mutations and deletions were generated in pFastbac HTC using standard restriction cloning. The Mdn1_AAA2ΔH2i_ construct was made by replacing amino acids 515-631 with the sequence AIASGS. Recombinant baculoviruses were generated using the Bac-to-Bac system (Thermo Fisher). High Five cells (Thermo Fisher B85502) were grown to ∼3.0 million cells per milliliter in Express Five SFM (Life Technologies 10486-025) supplemented with antibiotic-antimycotic (Life Technologies 15240–062) and 16 mM L-glutamine (Life Technologies 25030–081) before infection with a P0 virus at a 1:50 ratio. Cells were cultured in suspension (27 °C, shaking at 120 rpm) for 48 h prior to harvesting.

All purification steps were carried out on ice at 4 °C. Cells were lysed using a Dounce homogenizer (Thomas Scientific) in ∼30 mL of lysis buffer (50 mM Tris [pH 7.5], 400 mM NaCl, 1 mM MgCl2, 10% wt/vol glycerol, 20 mM imidazole, 5 mM 2-mercaptoethanol, 0.2 mM ATP, 1 mM PMSF, 3 U/mL Benzonase, 1× Roche complete protease inhibitor without EDTA) per liter of initial cell culture. The crude lysate was centrifuged at 80,000 rcf in a Type JA-30.50Ti rotor (Beckman Coulter) for 1 h, then filtered using 0.45-μm PVDF syringe filters (Fisher 13-1001-13). The clarified lysate was loaded onto a HisTrap FF Crude column (Cytiva 11000458) preequilibrated with wash buffer (50 mM Tris [pH 7.5], 400 mM NaCl, 1 mM MgCl2, 10% wt/vol glycerol, 20 mM imidazole, 5 mM 2-mercaptoethanol, 0.2 mM ATP). The column was washed with 10 mL wash buffer before elution with elution buffer (12.5 mM Tris [pH 7.5], 100 mM NaCl, 0.25 mM MgCl2, 10% wt/vol glycerol, 300 mM imidazole, 1.25 mM 2-mercaptoethanol, 50 μM ATP). The eluent was filtered and loaded onto either a HiTrap Q HP column for Mdn1-FL (Cytiva 17115301) or a Capto HiRes Q 5/50 column for Mdn1-ΔC (Cytiva 29275878). The proteins were eluted on a gradient of low salt (20 mM Tris [pH 7.5], 100 mM NaCl, 1 mM MgCl2, 10% wt/vol glycerol, 5 mM 2-mercaptoethanol, 0.2 mM ATP) to high salt buffer (20 mM Tris [pH 7.5], 1 M NaCl, 1 mM MgCl2, 10% wt/vol glycerol, 5 mM 2-mercaptoethanol, 0.2 mM ATP), and the relevant fractions were determined by SDS-PAGE. The pooled fractions were concentrated using a 100-kDa-cutoff Amicon Ultra-4 Centrifugal filter (Millipore UFC810096) and loaded onto a Superose 6 Increase 10/300 GL column (Cytiva 29091596) in sizing buffer (20 mM Tris [pH 7.5], 150 mM NaCl, 1 mM MgCl2, 3% wt/vol glycerol,1 mM DTT, 10 μM ATP). Peak fractions were concentrated, and the final protein concentration was determined using the colorimetric Bradford assay (Bio-Rad 5000006).

*S. pombe* Rix1 and Crb3 were cloned into pAceBac with a C-terminal twin-strep and 6x-His tag, respectively. Recombinant baculoviruses were generated using the Bac-to-Bac system (Thermo Fisher). High Five cells (Thermo Fisher B85502) were grown to ∼3.0 million cells per milliliter in Express Five SFM (Life Technologies 10486-025) supplemented with antibiotic-antimycotic (Life Technologies 15240–062) and 16 mM L-glutamine (Life Technologies 25030–081) before infection at 1:25 ratio of Rix1 P0 virus and a 1:120 ratio of Crb3 P3 virus. Cells were cultured in suspension (27 °C, shaking at 120 rpm) for 48 h prior to harvesting. All purification steps were performed at 4 °C. Cells were lysed using a Dounce homogenizer (Thomas Scientific) in ∼30 mL of lysis buffer (20 mM Tris [pH 7.5], 150 mM NaCl, 1 mM MgCl2, 5% wt/vol glycerol, 20 mM imidazole, 1 mM DTT, 1 mM PMSF, 3 U/mL Benzonase, 1× Roche complete protease inhibitor without EDTA) per liter of initial cell culture. The crude lysate was centrifuged at 80,000 rcf in a Type JA-30.50Ti rotor (Beckman Coulter) for 1 h, then filtered using 0.45-μm PVDF syringe filters (Fisher 13-1001-13). The clarified lysate was loaded onto a HisTrap FF Crude column (Cytiva 11000458) preequilibrated with wash buffer (20 mM Tris [pH 7.5], 150 mM NaCl, 1 mM MgCl2, 5% wt/vol glycerol, 20 mM imidazole, 1 mM DTT). The column was washed with 10 mL wash buffer before elution with elution buffer (20 mM Tris [pH 7.5], 150 mM NaCl, 1 mM MgCl2, 5% wt/vol glycerol, 200 mM imidazole, 1 mM DTT).The eluent was filtered and loaded onto a StrepTrap XT column (Cytiva 29401317), washed, and eluted in elution buffer (20 mM Tris [pH 7.5], 150 mM NaCl, 1 mM MgCl2, 5% wt/vol glycerol, 100 mM biotin, 1 mM DTT). The eluent was concentrated using a 100-kDa-cutoff Amicon Ultra-4 Centrifugal filter (Millipore UFC810096) and loaded onto a Superose 6 Increase 10/300 GL column (Cytiva 29091596) in sizing buffer (20 mM Tris [pH 7.5], 150 mM NaCl, 1 mM MgCl2, 5% wt/vol glycerol,1 mM DTT). Peak fractions were concentrated, and the final protein concentration was determined using the colorimetric Bradford assay (Bio-Rad 5000006).

The SNAP-MIDAS constructs were previously generated by subcloning Mdn1 aa 4,381-4,717 into pSNAP-tag(T7)-2 (NEB N9181S) downstream of the SNAP tag with upstream 6x-His and Tobacco Etch Virus (TEV) protease site^34^. For the ΔLoop-MIDAS construct, aa 4,458-4,496 are replaced with a GS linker. Both constructs were expressed and purified using the same protocol. MIDAS proteins were expressed in Escherichia coli Rosetta (DE3) pLysS cells (Merck 70954) grown in Miller’s LB medium (Difco 244610). Expression was induced at OD600 = 0.6 to 0.8 with 0.5 mM IPTG. All purification steps were carried out on ice or at 4 °C, following an established procedure^34^. Cells were lysed using an Emulsiflex-C3 homogenizer (Avestin, 4 cycles at ∼10,000 psi), and the crude lysate was centrifuged at 80,000 rcf in a Type JA-30.50Ti rotor (Beckman Coulter) for 60 minutes. The supernatant was filtered through a 0.22 μm PVDF syringe filter (Fisher 13-1001-12) and loaded onto a HisTrap HP column (GE Life Sciences 17-5247-01) pre-equilibrated with wash buffer (50 mM HEPES [pH 7.5], 150 mM NaCl, 1 mM MgCl2, 10% w/v glycerol, 20 mM imidazole, 5 mM 2-mercaptoethanol). The column was washed with 25 mL of wash buffer and eluted with wash buffer plus 400 mM imidazole. The eluent was treated with His-tagged TEV protease (∼0.1 mg/ml) and dialyzed against 1 L of dialysis buffer (20 mM HEPES [pH 7.5], 100 mM NaCl, 1 mM MgCl2, 10% w/v glycerol, 20 mM imidazole, 5 mM 2-mercaptoethanol) for 3 hours at 4°C. The supernatant was then loaded onto a HiTrap Q HP column (GE Life Sciences 29051325) and eluted over a gradient of low salt (same as dialysis buffer) and high salt (dialysis buffer with 1 M NaCl) buffers. Relevant factions were located by SDS-PAGE, pooled, and concentrated using a 30 kDa cutoff Amicon Ultra-4 centrifugal filter (Millipore UFC803008). The sample was then loaded onto a Superdex 200 Increase 10/300 GL column (GE Life Science 28990944) in sizing buffer (20 mM HEPES [pH 7.5], 150 mM NaCl, 1 mM MgCl2, 3% w/v glycerol, 1 mM DTT) and the peak fraction was selected. Peak fractions were concentrated, and the final protein concentration was determined using the colorimetric Bradford assay (Bio-Rad 5000006).

### Synthesis of Me-Rbin-1

Me-Rbin-1, or 7-methyl-3-((2-methylallyl)thio)-5H-[1,2,4]triazino[5,6-b]indole, was custom synthesized and validated at the Rutgers Molecular Design and Synthesis Core Facility inspired by existing protocols^33,34^. Briefly, to a suspension of the 7-methyl-5H-[1,2,4]triazino[5,6-b]indole-3-thiol (100 mg, 0.460 mmol) in DMF (5 mL) was added 3-bromo-2-methylprop-1-ene (62 mg, 0.46 mmol, 1.0 equivalent), and K2CO3 (96 mg, 0.69 mmol, 1.5 equiv.). The resulting solution was stirred at 80 ℃ for 3 hr. The progress of the reaction was monitored by LC/MS. The reaction mixture was cooled and was added to ice-cold-water. The precipitated solid was filtered, was washed with 30% EtOAc/hexane, and was dried under air to afford the title compound 7-methyl-3-((2-methylallyl)thio)-5H-[1,2,4]triazino[5,6-b]indole as light brown solid (80 mg, 0.30 mmol, 64%). 1H NMR (600 MHz, d6-DMSO) δ 12.52 (s, 1H), 8.15 (d, J = 7.9 Hz, 1H), 7.36 (s, 1H), 7.24 (d, J = 7.9 Hz, 1H), 5.11 (s, 1H), 4.96 – 4.85 (m, 1H), 3.97 (s, 2H), 2.51 (s, 3H), 1.85 (s, 3H). Also noted, 3.3 (s, H2O). 13C NMR (151 MHz, d6-DMSO) δ 166.2, 146.8, 141.4, 141.0, 140.8, 140.7, 123.8, 121.2, 115.2, 114.1, 112.7, 36.5, 21.9, 21.4. Calculated for C14H15N4S[M+H]+ 271.1017, found 271.1019.

### NADH-coupled steady-state ATPase assay

ATPase assays were performed using time-course fluorescence measurements in a Tecan Spark Microplate reader (346 nm excitation, 440 nm emission). All assays were carried out in Mdn1 assay buffer (20 mM Tris [pH 7.5], 150 mM NaCl, 1 mM MgCl2, 1 mM DTT) supplemented with 200 μM NADH (Sigma N7410), 1 mM phosphoenolpyruvic acid (Sigma P7127), 30 U/mL D-lactic dehydrogenase (Sigma L1254), and 30 U/mL pyruvate kinase (Sigma P9136). Unless otherwise stated, 1 mM of Mg-ATP (Sigma A2383) was present. In experiments with Rbin-1 present, 2% DMSO and 2 mM sodium sulfate were added to the assay buffer. Non-enzymatic binding partners MIDAS, MIDAS-ΔLoop, or Rix1-Crb3 were added at the stated concentration and incubated with the stated Mdn1 construct for ten minutes at room temperature before starting the reaction by adding ATP. Negative controls were run for all conditions by adding everything except Mdn1. Reaction velocities were determined by linear fitting to fluorescence time course data and dividing by the total Mdn1 concentration (25 nM). ATPase rates (V) as a function of ATP concentration (S) were fitted to the Michaelis-Menten equation:

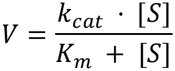

For Rix1-Crb3 and MIDAS titrations, ATPase rates were fitted to a dose response equation:

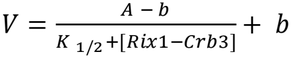

For Rbin-1 titrations, ATPase rates (V) were fitted to a dose-response equation:

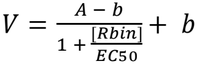

Where A and b report on the top and bottom of the curve, respectively. All experiments were repeated at least 3 non-simultaneous times with at least two unique recombinant preparations of each Mdn1 or binding partner construct used. All data analysis and fitting were performed in MATLAB (MathWorks, Inc, Natick Ma).

### Mass photometry binding assay

Micro Coverglass slides (Electron Microscopy Sciences, Hatfield, PA) and CultureWell reusable gaskets (Grace Bio-Labs, Inc., Bend, OR) were prepared by sequential washing with water, isopropanol, and water. All mass photometry measurements were performed using a TwoMP instrument (Refeyn Ltd, Oxford, UK). Mdn1 and Rix1-Crb3 were mixed at 200 nM of each in binding buffer [20 mM Tris pH 7.5, 150 mM NaCl, 1 mM MgCl2] and incubated on ice for 10 min. In nucleotide experiments, buffer was supplemented with either 1 mM Mg-ATP, Mg-ADP, Mg-AMP-PNP, or Mg-ATP + 1 µM Rbin-1 depending on the reactions tested. For each measurement, 10 μL of buffer was added to a well prior to focusing. From each sample, 0.6 μL was added to the corresponding buffer droplet, resulting in final protein concentrations of 12 nM. Movies were recorded for 60 s using AcquireMP (Refeyn, Ltd, Oxford, UK). Movies were analyzed in DiscoverMP (Refeyn, Ltd, Oxford, UK), and histograms of molecular weights were fitted to a 1D Gaussian, returning a mean molecular weight, standard deviation, and counts, all of which were reported in text. Percent Mdn1 bound was calculated as the sum of counts assigned to Mdn1-Rix1-Crb3 complexes divided by the sum of counts assigned to all Mdn1 containing species.

### Sample preparation and negative-stain electron microscopy

Purified Mdn1 constructs (Mdn1, Mdn1_E1757K_, and Mdn1_AAA2ΔH2i_) were diluted to a final concentration of 30 nM in a base buffer containing 20 mM Tris-HCl, pH 7.5, 150 mM NaCl, 1 mM MgCl₂, and 3% glycerol. To capture specific conformational states, the 30 nM protein samples were prepared under three different conditions: (1) for the apo state, no additional ligands were added; (2) for the AMP-PNP bound state, the samples were supplemented with 1 mM AMP-PNP and 1 mM DTT; and (3) for the ATP/Rbin-1 bound state, the samples were supplemented with 1 mM ATP, 1 µM Rbin-1, 2 mM Na₂SO₄, 0.2% DMSO, and 1 mM DTT. For the Mdn1+ Rix1–Crb3 complex sample, Mdn1 and the purified Rix1-Crb3 complex were mixed on ice for ∼30 minutes in the base buffer without additional ligands (apo) at 425 nM and 600 nM, respectively, before rapid dilution to 21.25 nM and 30 nM respectively when adding to the grid.

For NSEM, 5 µL of the respective protein mixture was applied to a freshly glow-discharged carbon-coated copper grid (CF400-CU-50, 400 mesh, Electron Microscopy Sciences). After a 2-minute incubation on the grid, excess sample was removed using side blotting with filter paper, and the grid was immediately stained with 1% (w/v) uranyl acetate. For the Mdn1–Rix1-Crb3 complex, grids were glow-discharged for 30 s, the sample was allowed to adsorb for 5 s before side blotting, and the grid was stained with 2% (w/v) uranyl acetate. All images were acquired using a Philips CM12 transmission electron microscope operating at an accelerating voltage of 80 kV. Micrographs were recorded on an AMT-XR11 digital camera at a nominal magnification of 60,000× for the apo states of Mdn1 and Mdn1_AAA2ΔH2i_ and for the Mdn1–Rix1 complex, and at 100,000× for all other Mdn1 samples, yielding calibrated pixel sizes of 3.04 and 1.83 Å/pixel, respectively.

### Image processing and 3D reconstruction

Image processing and 3D reconstructions for all datasets were performed using cryoSPARC(v5). Particles were automatically picked and extracted using blob and template picking. To remove false positives, aggregated particles, and edge artifacts, multiple rounds of 2D classification were performed. The selected particles from 2D classification were then subjected to ab-initio reconstruction to generate initial 3D models. To resolve compositional and conformational heterogeneity, the particles were further classified using heterogeneous refinement. This step allowed for the curation of homogeneous particle sets and the separation of distinct structural states (e.g., separating conformations with and without the MIDAS domain in the Mdn1 ATP+Rbin-1 dataset). The final 3D maps were generated from these curated subsets. The global resolutions of the final maps were estimated based on the gold-standard Fourier Shell Correlation (GSFSC) = 0.143 criterion. The detailed statistics for data collection, particle curation, and map resolutions for all constructs (Mdn1, Mdn1_E1757K_, and Mdn1_AAA2ΔH2i_) across different nucleotide states (apo, AMP-PNP, and ATP+Rbin-1), as well as the Mdn1+ Rix1–Crb3 complex (apo), are summarized in Table S1. Final maps were visualized and rendered in UCSF ChimeraX at contour levels of 5–8 standard deviations (sdLevel; ∼7 on average) for comparison of density occupancy at the MIDAS docking site. For each map, the contour level was selected within this range such that the volume enclosed by the AAA ring was comparable across maps. Rigid-body fitting was performed in ChimeraX. For maps in which MIDAS density was present at the docked site on the AAA ring, the *S. pombe* Mdn1 ATP + Rbin-1 model (PDB ID: 6ORB), which includes the docked MIDAS domain, was fitted into the NSEM maps. To assess twisting of the linker domain in the Mdn1_E1757K_ apo classes, the linker region of the *S. pombe* Mdn1 AMP-PNP model (PDB ID: 6OR6) was fitted as a separate rigid body. The Rix1–Crb3 model (PDB ID: 6YLE) was fitted into the Rix1–Crb3 map obtained from the Mdn1 + Rix1–Crb3 (apo) dataset.

### Linker angle measurement

To compare linker orientations across constructs and nucleotide conditions, all final maps were aligned on the AAA ring in UCSF ChimeraX, so that the ring occupied the same position and orientation in every map. Images of the aligned maps were recorded from two fixed viewing directions: one showing linker displacement along the MIDAS-directed axis and one showing displacement along the Rix1-directed axis. In each view, the angle of the linker long axis relative to a reference line through the center of the AAA+ ring was measured using the angle tool in Fiji. Angles along the MIDAS-directed axis range from 0° (linker tilted toward the ring, on the MIDAS contact side) to 180° (away from the ring). Angles along the Rix1-directed axis range from 0° (linker farthest from Rix1–Crb3) to 180° (linker directed toward the Rix1–Crb3 contact side). Because the measurements were made on images of low-resolution negative-stain maps, the reported angles are approximate.

### Plasmids and yeast strains

Plasmid pML117 expressing RPL2501-sfGFP was generated by cloning a gene block containing pADH1-RPL2501 into pAV0661^50^. Table S2 lists the yeast strains used. Strain KJM14 was generated by backcrossing strain KJM03 with wild-type. Strains KJM16 and KJM17 were generated by transformation with *Pme*I cut pML117 to integrate RPL2501-sfGFP, and subsequent transformation with *Spe*I cut pAV0765 to integrate an NLS-mCherry expression vector^50^.

### *S. Pombe* growth and Rbin-1 inhibition

For growth rate curves, cells were cultured at 30 °C in YES (yeast extract with supplements) medium with vigorous shaking (220 rpm). Mid-log cultures (OD600 = 0.5 -0.8) were diluted to OD600 = ∼0.001 (wt strain XYZ) or ∼0.002 (KJM03 *mdn1-E1757K*). 16 hours after dilution, OD600 was measured hourly. Curves were fit to an exponential growth equation to determine doubling time (*t_d_*):

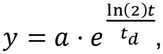

where *a* is the starting dilution value. For the Rbin-1 inhibition curves, mid-log cultures (OD600 = 0.5 - 0.8) were diluted to OD600 = ∼0.01 and either Rbin-1 or DMSO alone was added, accounting for no more than 1/1000 of the total culture volume. Cell density was measured at the reported concentrations when OD600 reached ∼1 in the DMSO control. The curves were fit to a two-parameter dose-response curve to determine GI50:

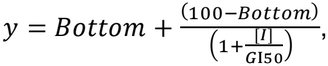

where *[I]* is the inhibitor concentration, and *bottom* is a y offset at maximum inhibition.

### Ribosome export curve

Cells were grown overnight at 30 °C in liquid YES medium (160 rpm) and then diluted to OD600 = ∼0.001 (wild-type strain KJM16) or ∼0.002 (KJM17, *mdn1-E1757K*). When the cultures reached an OD600 = ∼0.3, 1 µM Rbin-1 was added. Two hours later, cells were washed twice with H_2_O and resuspended in pre-warmed, drug-free YES media. Samples were fixed at the reported timepoints with 4% paraformaldehyde in 1X PBS pH= 7.4 for 15 minutes. Fixation was quenched with 125 mM glycine. Cell pellets were washed twice with 1X PBS pH =7.4 and stored at 4 °C until imaging.

### Rpl2501-sfGFP quantification

Fixed cells were resuspended in 70% ice-cold ethanol for 5 minutes before adding an equal volume of Vectashield plus DAPI (Vector Laboratories H-1200) and mounting on pads of 1% agarose (Promega V3121) on depression slides. Images were acquired on a Zeiss Axioplan 2 microscope with a 100x objective (Plan-APOCHROMAT 100x/1.40 Oil DIC; Zeiss) using identical exposure conditions. Quantification was completed in Fiji (ImageJ2 version 2.16.0/1.54p). Cells with clear crescent-shaped DAPI-staining of genomic DNA were chosen for analysis. Intensity of GFP in the nucleolus (demarcated by the NLS-mCherry signal that did not overlap with DAPI) was divided by the intensity of GFP in the NLS-mCherry deficient cytoplasm. The outside boundaries of the cytoplasm were defined by DIC imaging. Ratios from a total of at least 90 cells were obtained from three biological replicates. The washout curve was fitted to a three-parameter exponential decay equation:

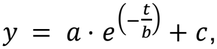

where *b* represents the time constant of ribosomal export.

## SUPPLEMENTAL INFORMATION

Seven supplemental figures and two supplemental tables

## ACKNOWLEDGEMENTS

We thank members of the Mickolajczyk and Gartenberg Labs for useful discussions. We thank the lab of Dr. Danesh Moazed for the kind gift of *S. pombe* strains containing Mdn1_E1757K_, and the lab of Dr. Mikel Zarateigui for the gift of ZB3145 and ZB3145 strains of wild-type *S. pombe*. We thank Dr. Anuja George and Dr. Nancy Walworth for access to the Zeiss Axioplan 2 microscope. We thank Rajesh Patel for his technical knowledge and the RWJMS Core EM facility that he manages. We thank Dr. Haiyan Zheng and Caifeng Zhao at the Rutgers Biological Mass Spectrometry Facility for mass photometry access; we acknowledge support from NIH grant S10 OD038160 for the Refeyn Two-MP Mass Photometer. We thank Dr. Jacques Y. Roberge and Dr. Pankaj Sharma at the Molecular Design and Synthesis Core Facility at Rutgers University for synthesizing and validating the Rbin-1 inhibitors used in this study. Support for this work was provided by the National Institutes of Health through grant R35GM157075 (K.J.M.). Additional support was provided by the New Jersey Health Foundation through grant PC 114-23 (K.J.M.), and by the Office of Research at Rutgers through a Busch Biomedical Grant (K.J.M.). This work was also supported by a New/Junior Investigator Pilot Award (K.J.M.) funded through the National Cancer Institute of the National Institutes of Health under Award Number P30CA072720 (Rutgers Cancer Institute). The content is solely the responsibility of the authors and does not necessarily represent the official views of the National Institutes of Health.

## AUTHOR CONTRIBUTIONS

K.J.M. conceived the project. M.E., H.C., E.K., A.R., and H.S. performed cloning and protein preparation. M.E., A.R., and H.S. carried out steady-state enzymatic assays. E.K. and M.E. carried out mass photometry experiments. H.C. carried out all negative-stain electron microscopy experiments, image processing, and structural analysis. M.E. and E.K. carried out S. pombe experiments, with guidance and organization from M.G.. K.J.M. wrote the paper with M.G., and with input from all authors.

## DECLARATION OF INTERESTS

The authors declare no competing interests.

## Notes

### Competing Interest Statement

The authors have declared no competing interest.

