## Supplementary material for "Rix1 binding drives Mdn1 activation during ribosome biogenesis": Supp Material

#Correspondence: keith.mickolajczyk@rutgers.edu


This PDF file includes:

Figs. S1 to S7
Tables S1 to S2

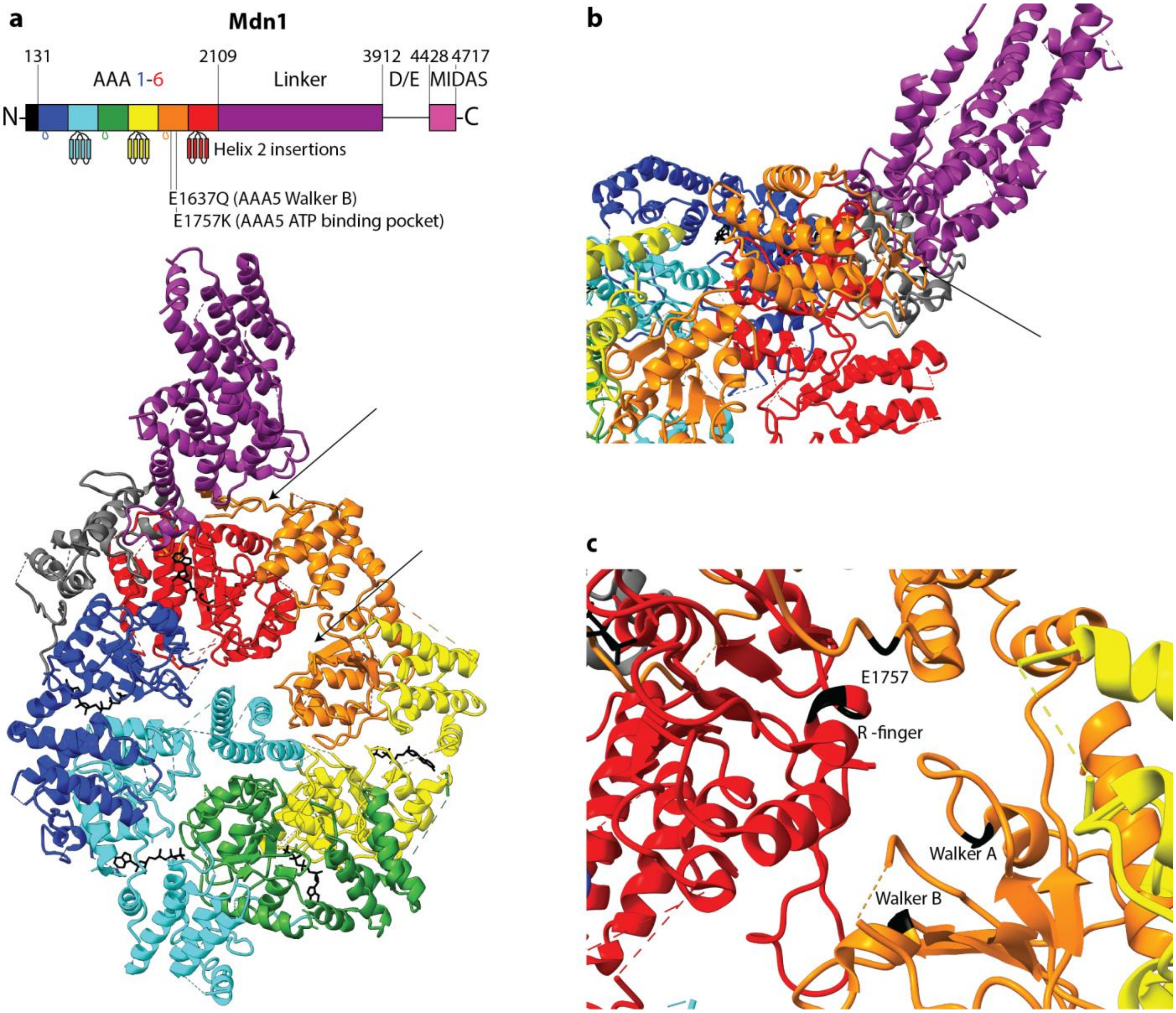


**Figure S1. Structural analysis of Mdn1 AAA5 subunit**

(a) Domain diagram of Mdn1 from *Schizosaccharomyces pombe* highlighting the helix 2 insertion (H2i) of each AAA domain and the location of AAA5 mutants. Model below of Mdn1 with AMPPNP (in black) shows that AAA1, AAA2, AAA3, AAA4, and AAA6 each have a nucleotide bound (PDB 6OR5). AAA5 has no nucleotide and is in the open state (black arrow). Additionally, AAA5 makes contacts with the linker domain (black arrow).

(b) Additional view from panel a showing contacts between AAA5 and the Linker domain (PDB 6OR5).

(c) Zoomed in view of the empty AAA5 binding pocket from PDB 6OR5. The AAA5 Walker A and B residues, and the contributing R-finger residues from AAA6 are shown in black. Amino acid E1757 is also shown in black. Although this model does not have exact amino acid orientations, E1757 is poised right at the nucleotide binding pocket.

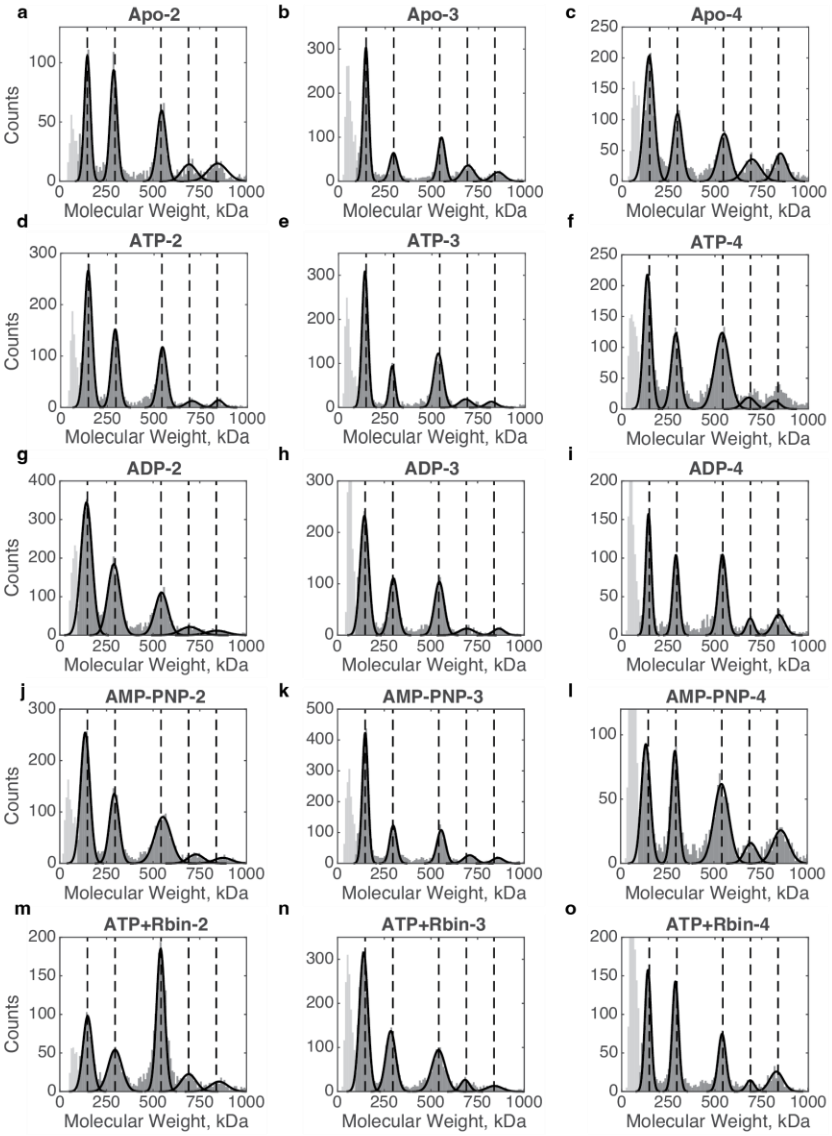


**Figure S2. Additional mass photometry replicates for Mdn1 binding to Rix1-Crb3 in different nucleotides**

(a-c) Mass photometry data of Mdn1 and Rix1Crb3 in the apo state. Fitted Gaussians at 148±16.6 kDa (N=489), 289±19.0 kDa (N=496), 546±25 kDa (N=415), 693±40 kDa (N=149), 846±51 kDa (N=213); 147±14.8 kDa (N=1251), 295±21 kDa (N=554), 694±33 kDa (N=331), 694±33 kDa (N=331), 855±34 kDa (N=197); 145±27 kDa (N=1526), 297±25 kDa (N=762), 547±33 kDa (N=708), 696±45 kDa (N=446), 849±33 kDa (N=416) for panels a-c, respectively.

(d-f) Mass photometry data of Mdn1 and Rix1Crb3 with 1 mM Mg-ATP. Fitted Gaussians at 147±21 kDa (N=1557), 292±21 kDa (N=890), 545±25 kDa (N=785), 704±34 kDa (N=121), 844±25 kDa (N=100); 142±16.2 kDa (N=1395), 288±15.6 kDa (N=408), 535±25 kDa (N=854), 681±34 kDa (N=177), 819±30 kDa (N=110); 138±21 kDa (N=1274), 290±24 kDa (N=817), 538±39 kDa (N=1340), 710±35 kDa (N=290), and 843±41 kDa (N=404) for panels d-f, respectively. (g-i) Mass photometry data of Mdn1 and Rix1Crb3 with 1 mM Mg-ADP. Fitted Gaussians at 143±30 kDa (N=2880), 290±33 kDa (N=1695), 545±35 kDa (N=1080), 697±52 kDa (N=313), 841±56 kDa (N=184); 144±23 kDa (N=1488), 299±24 kDa (N=740), 545±26 kDa (N=753), 692±40 kDa (N=144), 864±30 kDa (N=108); 144±15.1 kDa (N=662), 291±17.3 kDa (N=501), 540±23 kDa (N=668), 689±21 kDa (N=128), 842±32 kDa (N=237) for panels g-i, respectively.

(j-l) Mass photometry of Mdn1 and Rix1Crb3 with 1 mM Mg-AMP-PNP. Fitted Gaussians at 136±25 kDa (N=1770), 292±26 kDa (N=980), 552±44 kDa (N=1107), 729±41 kDa (N=200), 874±47 kDa (N=142); 148±15.7 kDa (N=1851), 298±19.1 kDa (N=652), 555±23 kDa (N=692), 708±32 kDa (N=237) 859±30 kDa (N=151); 135±24 kDa (N=620), 291±19.8 kDa (N=483), 540±40 kDa (N=688), 697±33 kDa (N=145), 858±43 kDa (N=309)

(m-o) Mass photometry of Mdn1 and Rix1Crb3 with 1 mM Mg-ATP and 1 µM Me-Rbin-1. Fitted Gaussians at 149±25 kDa (N=679), 296±37 kDa (N=558), 540±22 kDa (N=1133), 690±40 kDa (N=251), 853±46 kDa (N=166); 140±23 kDa (N=2022), 285±27 kDa (N=1032), 541±36 kDa (N=945), 683±24 kDa (N=178), 840±42 kDa (N=149); 141±16.6 kDa (N=729), 288±17.2 kDa (N=684), 538±21 kDa (N=438), 689±22 kDa (N=89), 826±36 kDa (N=259) for panels m-o, respectively.

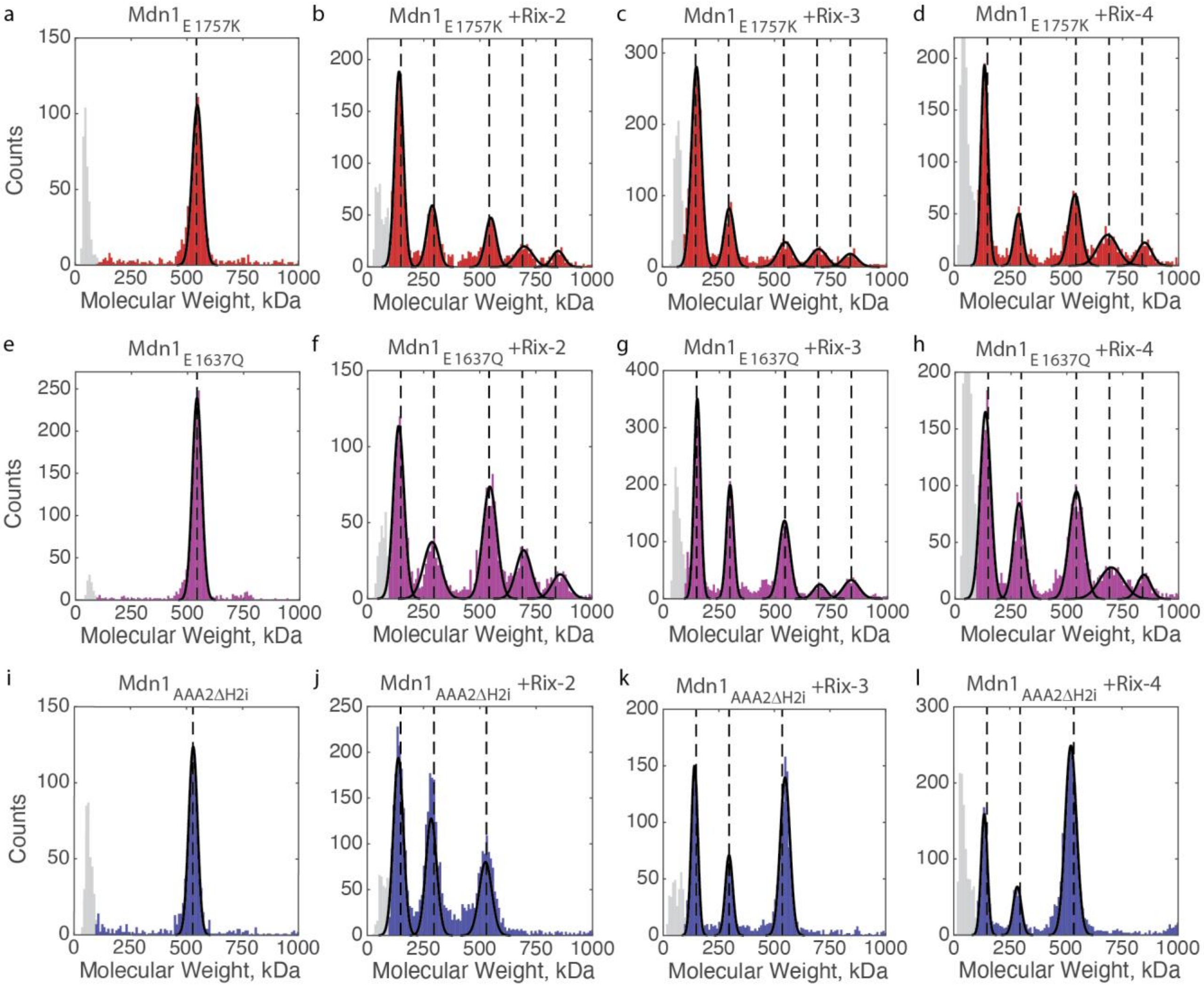


**Figure S3. Additional mass photometry replicates for Mdn1 mutants binding to Rix1-Crb3**

(a) Mass photometry data of $Mdn1_{E1757K}$. Fitted Gaussian at 546±23 kDa contains N=677 counts.

(b-d) Mass photometry data of $Mdn1_{E1757K}$ and Rix1-Crb3. Fitted Gaussians at 140±19.5 kDa (N=1024), 288±24 kDa (N=396), 549±24 kDa (N=317), 698±38 kDa (N=209), and 849±27 kDa (N=116); 152±22 kDa (N=1721), 298±22 kDa (N=505), 548±33 kDa (N=318), 697±35 kDa (N=245), and 838±33 kDa (N=168); 135±15.7 kDa (N=846), 286±19.7 (N=274), 538±27 (N=514), 684±44 kDa (N=363), and 849±31 kDa (N=191) for panels b-d, respectively.

(e) Mass photometry data of $Mdn1_{E1637Q}$. Fitted Gaussian at 542±21 kDa (N=1399).

(f-h) Mass photometry data of $Mdn1_{E1637Q}$ and Rix1-Crb3. Fitted Gaussians at 139±24 kDa (N=759), 288±38 kDa (N=394), 545±31 kDa (N=636), 696±34 kDa (N=302), 859±37 kDa (N=165); 151±14.8 kDa (N=1446), 297±16.2 kDa (N=900), 540±25 kDa (N=952), 697±28 kDa (N=195), 837±35 kDa (N=319); 136±24 kDa (N=1103), 286±25 kDa (N=588), 543±32 (N=845), 699±53 kDa (N=409), and 845±30 kDa (N=178) for panels f-h, respectively.

(i) Mass photometry data of $Mdn1_{AAA2\Delta H2}$. Fitted Gaussian at 530±19.6 kDa (N=676).

(j-l) Mass photometry data of $Mdn1_{AAA2\Delta H2}$ and Rix1-Crb3. Fitted Gaussians at138±22 kDa (N=1188), 284±24 kDa (N=854), and 525±28 kDa (N=626); 141±14.5 kDa (N=607), 296±16.7 kDa (N=330), and 535±22 kDa (N=857); 136±14.0 kDa (N=622), 283±18.1 kDa (N=320), and 522±25 kDa (N=1734) for panels j-l, respectively.

**a**

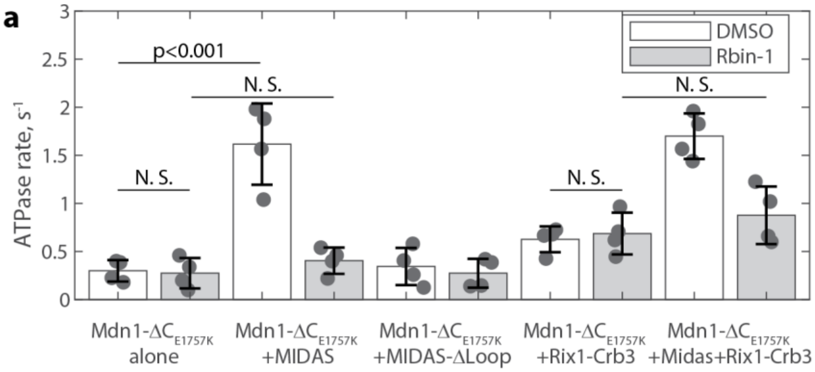


**b**

| Category 1:DMSO vs Rbin-1 within each substrate type | | | |
| --- | --- | --- | --- |
| **Group A** | **Group B** | **Difference** | **p value** |
| Alone, DMSO | Alone, Rbin-1 | 0.025 | 1 |
| MIDAS, DMSO | MIDAS, Rbin-1 | 1.2125 | 7.55E-07 |
| MIDAS-ΔLoop, DMSO | MIDAS-ΔLoop, Rbin-1 | 0.07 | 1 |
| Rix1-Crb3, DMSO | Rix1-Crb3, Rbin-1 | -0.06 | 1 |
| MIDAS and Rix1-Crb3, DMSO | MIDAS and Rix1-Crb3, Rbin-1 | 0.8225 | 6.46E-04 |

| Category 2: Compare all DMSO conditions | | | |
| --- | --- | --- | --- |
| **Group A** | **Group B** | **Difference** | **p value** |
| Alone, DMSO | MIDAS, DMSO | -1.3175 | 1.36E-07 |
| Alone, DMSO | MIDAS-ΔLoop, DMSO | -0.045 | 1 |
| Alone, DMSO | Rix1-Crb3, DMSO | -0.3275 | 1 |
| Alone, DMSO | MIDAS and Rix1-Crb3, DMSO | -1.4 | 3.68E-08 |
| MIDAS, DMSO | MIDAS-ΔLoop, DMSO | 1.2725 | 2.82E-07 |
| MIDAS, DMSO | Rix1-Crb3, DMSO | 0.99 | 3.36E-05 |
| MIDAS, DMSO | MIDAS and Rix1-Crb3, DMSO | -0.0825 | 1 |
| MIDAS-ΔLoop, DMSO | Rix1-Crb3, DMSO | -0.2825 | 1 |
| MIDAS-ΔLoop, DMSO | MIDAS and Rix1-Crb3, DMSO | -1.355 | 7.48E-08 |
| Rix1-Crb3, DMSO | MIDAS and Rix1-Crb3, DMSO | -1.0725 | 8.03E-06 |

| Category 3: Compare all Rbin-1 conditions | | | |
| --- | --- | --- | --- |
| **Group A** | **Group B** | **Difference** | **p value** |
| Alone, Rbin-1 | MIDAS, Rbin-1 | -0.13 | 1 |
| Alone, Rbin-1 | MIDAS-ΔLoop, Rbin-1 | -3.89E-16 | 1 |
| Alone, Rbin-1 | Rix1-Crb3, Rbin-1 | -0.4125 | 0.6548 |
| Alone, Rbin-1 | MIDAS and Rix1-Crb3, Rbin-1 | -0.6025 | 0.0307 |
| MIDAS, Rbin-1 | MIDAS-ΔLoop, Rbin-1 | 0.13 | 1 |
| MIDAS, Rbin-1 | Rix1-Crb3, Rbin-1 | -0.2825 | 1 |
| MIDAS, Rbin-1 | MIDAS and Rix1-Crb3, Rbin-1 | -0.4725 | 0.2611 |
| MIDAS-ΔLoop, Rbin-1 | Rix1-Crb3, Rbin-1 | -0.4125 | 0.6548 |
| MIDAS-ΔLoop, Rbin-1 | MIDAS and Rix1-Crb3, Rbin-1 | -0.6025 | 0.0307 |
| Rix1-Crb3, Rbin-1 | MIDAS and Rix1-Crb3, Rbin-1 | -0.19 | 1 |

**Figure S4. Mdn1-ΔCE1757K activation by MIDAS, Rix1-Crb3, or both and inhibition by Rbin-1**

(a) The ATPase rate of Mdn1-Δ$C_{E1757K}$ alone, with MIDAS (1 µM), with MIDAS-ΔLoop (1 µM), with Rix1-Crb3 (0.56 µM), or with both MIDAS and Rix1-Crb3 added. All conditions were run in both DMSO and with Rbin-1 (10 µM). Data shown as mean±SD (with each measurement shown as a dot) for N=4 repeats using at least 2 unique preparations of each recombinant protein involved. Statistical significance was assessed via a two-way ANOVA with a post hoc Bonferroni correction adjusting for all 45 pairwise combinations.

(b) Results from the two-Anova for all comparisons for DMSO vs Rbin-1 for each binding partner, between each binding partner in DMSO, and between each binding partner in Rbin-1. Reported p values apply a post hoc Bonferroni correction adjusting for all 45 pairwise combinations.

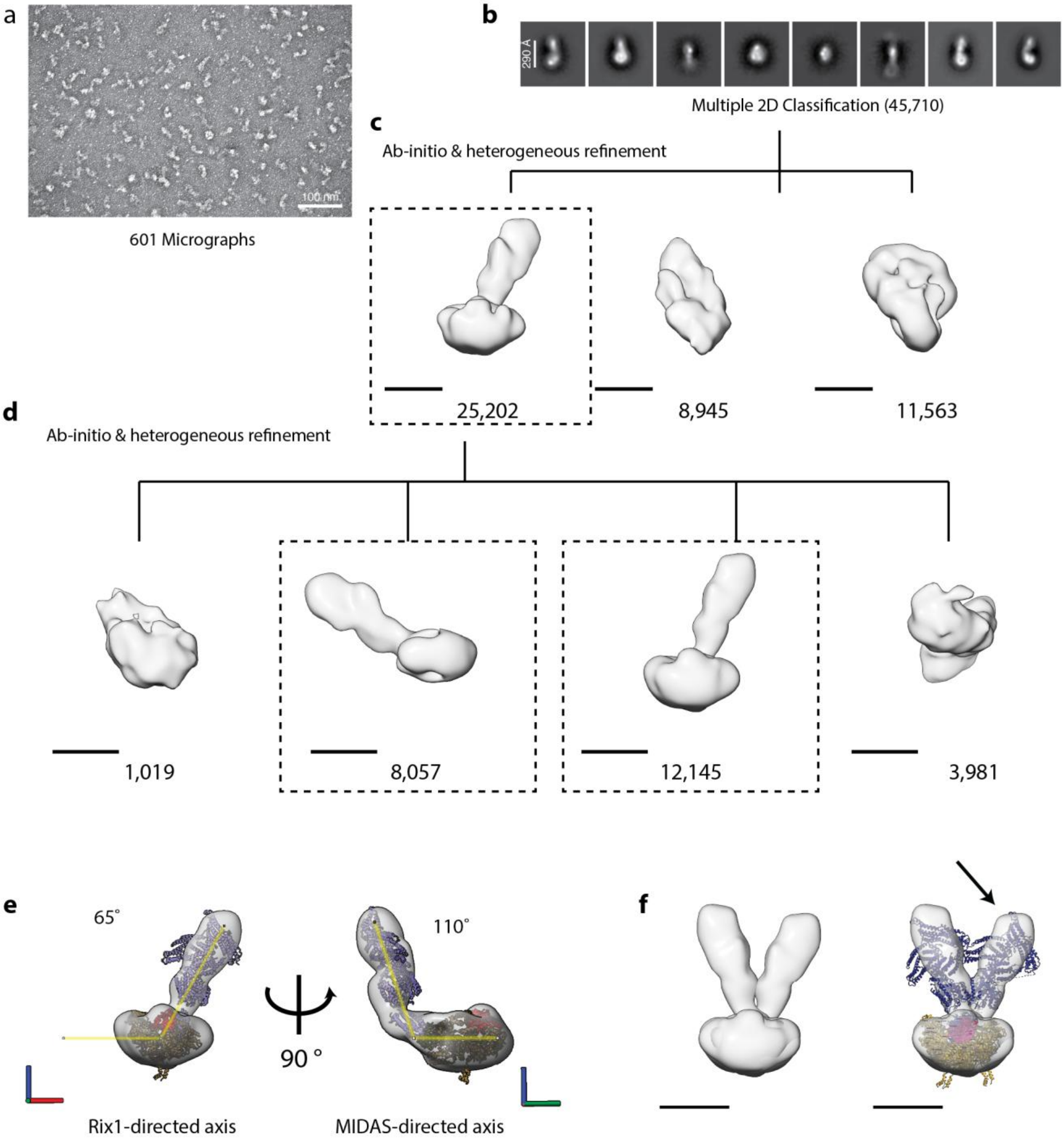


**Figure S5. Negative stain EM processing workflow for Mdn1 with ATP + Rbin-1**

(a) Representative micrograph. In total, 601 micrographs were collected. Scale bar, 100 nm.

(b) Representative 2D class averages from multiple rounds of 2D classification, keeping 45,710 particles. Scale bar, 290 Å.

(c) Ab-initio reconstruction and heterogeneous refinement gave three classes (25,202, 8,945 and 11,563 particles). The class in the dashed box was carried forward.

(d) A second round of ab-initio reconstruction and heterogeneous refinement gave four classes (1,019, 8,057, 12,145 and 3,981 particles). The two classes in dashed boxes (12,145 and 8,057 particles) correspond to C1 (60%) and C2 (40%) of Mdn1 ATP + Rbin-1 in **Fig. 4a**.

(e) Example of C1 showing rigid-body fitting of the model PDB 6ORB at two views. Yellow lines demonstrate how linker angles were measured in each the Rix1-directed and MIDAS-directed aces.

(f) Class1 map and its mirror image made by flipping the map in ChimeraX overlaid on one another. On the right, each has PDB 6ORB rigid-body fitted. At this resolution, the handedness of the map cannot be determined. The arrow shows the selected handedness used for all NSEM data presented. Scale bars in (c–f), 10 nm.

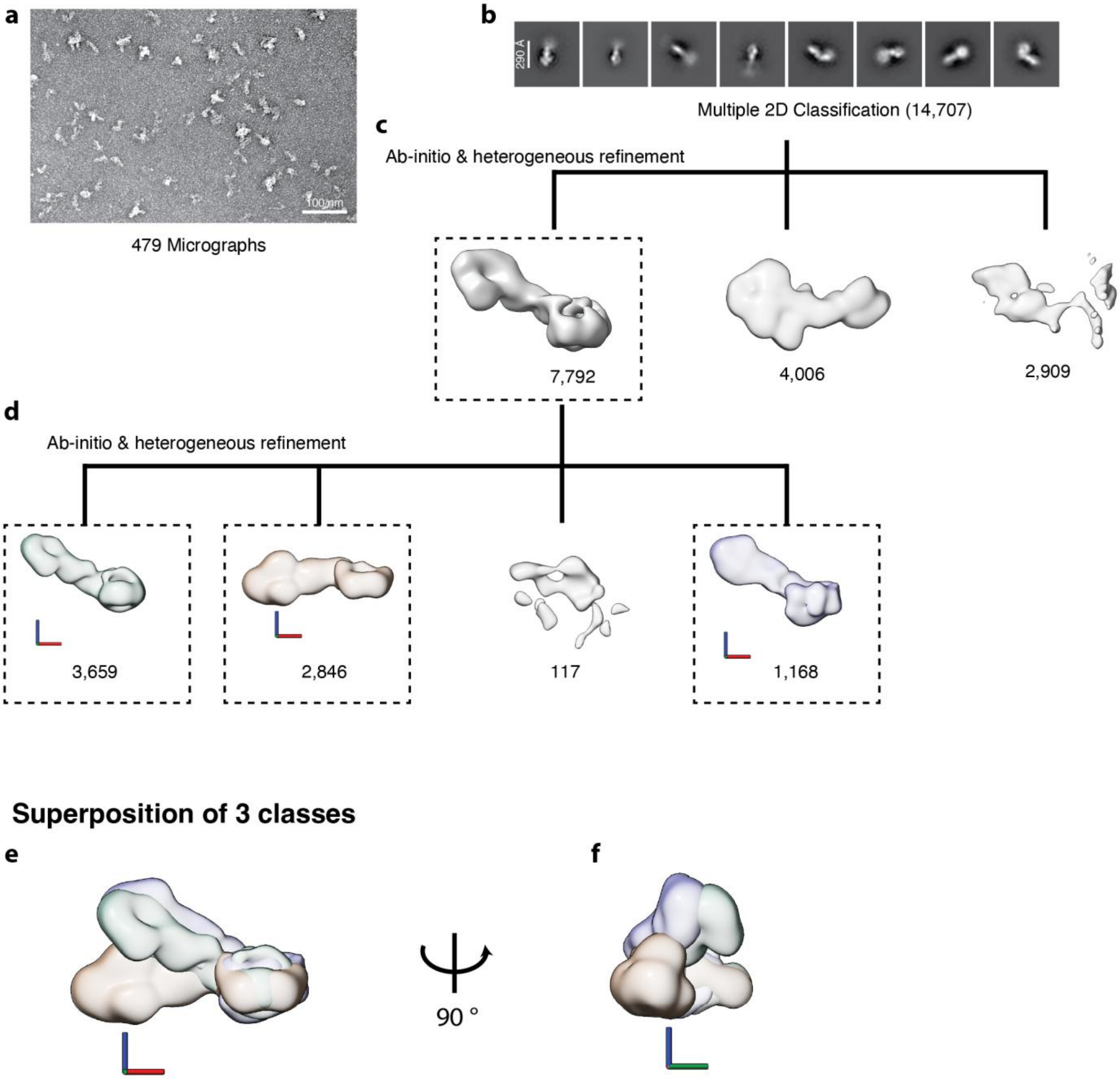


**Figure S6. Negative stain EM processing workflow for $Mdn1_{E1757K}$ apo**

(a) Representative micrograph. In total, 479 micrographs were collected. Scale bar, 100 nm.

(b) Representative 2D class averages from multiple rounds of 2D classification, keeping 14,707 particles. Scale bar, 290 Å.

(c) Ab-initio reconstruction and heterogeneous refinement gave three classes (7,792, 4,006 and 2,909 particles). The class in the dashed box was carried forward.

(d) A second round gave four classes (3,659, 2,846, 117 and 1,168 particles). The three classes in dashed boxes, C1 (3,659; Muted Teal), C2 (2,846; Muted Orange) and C3 (1,168; Muted Purple), correspond to C1–C3 of apo Mdn1E1757K in Fig. 4c (48%, 37%, 15%).

(e, f) The three classes overlaid. (f) is rotated 90° relative to (e). The coordinate axes show map orientation.

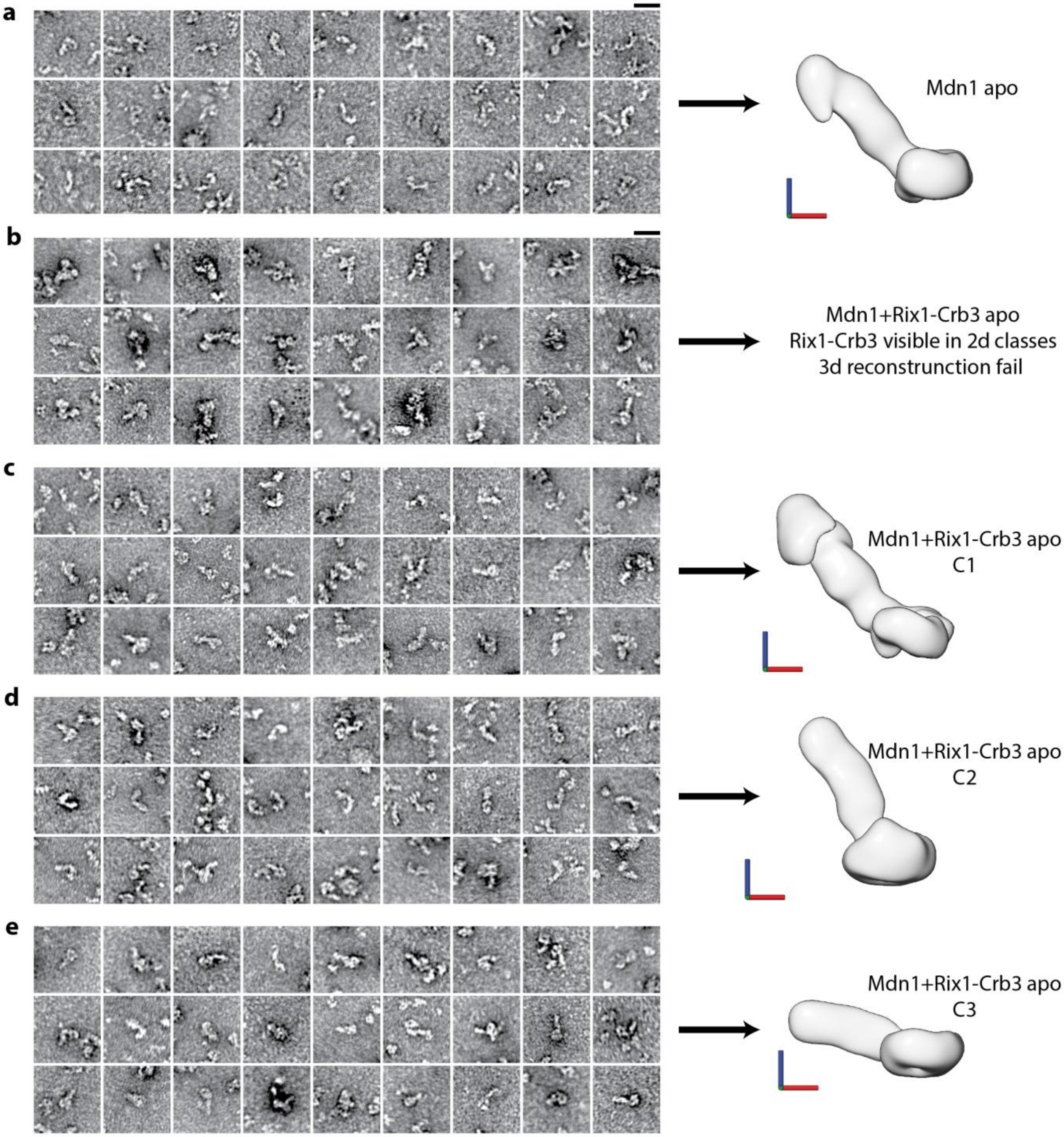


**Figure S7. Representative NSEM particles of Mdn1 in the apo state with and without Rix1-Crb3**

(a) Representative raw images of particles of Mdn1 alone in the apo state, and the resulting 3D reconstruction (**Fig. 4a**).

(b) Representative raw images of particles of Mdn1 with Rix1-Crb3 in the apo state derived from 2D classes where Rix1-Crb3 signal was detected (**Fig. 5d**, orange box).

(c-e) Representative raw images of particles of Mdn1 with Rix1-Crb3 in the apo state derived from 2D classes where Rix1-Crb3 signal was not detected (**Fig. 5e**, cyan box), and the resulting 3D reconstructions (**Fig. 5f**). The coordinate axes show map orientation. Particle images were re-extracted from the micrographs with a 778 Å box (256 px at 3.04 Å/px, Fourier-cropped to 128 px at 6.08 Å/px) and normalized to the background. For each class, 50 particles were drawn at random without replacement (fixed seed) and inspected by eye. Particles judged as junk (aggregates or stain artifacts) were excluded (C1, 14 of 50; C2, 14 of 50; C3, 21 of 50). The same procedure was used for (a) and (c), except that 100 particles were drawn for (a) (38 of 100 excluded) and 50 for (c) (19 of 50 excluded). In each gallery, the first 27 remaining particles in draw order are shown. All images are shown on the same grayscale (±3 SD of background). Scale bars, 30 nm.

**Table S1. Negative-stain EM data collection and processing statistics**

| Construct | Condition | Micrographs | Initial Particles (2D) | Final Particles (3D) | Conformation | Resolution (Å) |
|---|---|---|---|---|---|---|
| Mdn1 | apo | 541 | 31,027 | 11,598 | Single conformation | 26.00 |
| | AMP-PNP | 541 | 40,780 | 22,436 | Single conformation | 20.93 |
| | ATP + Rbin-1 | 601 | 25,548 | 12,145 | Conformation 1 | 23.19 |
| | | | | 8,057 | Conformation 2 | 25.99 |
| $Mdn1_{E1757K}$ | apo | 479 | 6,941 | 3,659 | Conformation 1 | 31.89 |
| | | | | 2,846 | Conformation 2 | 33.00 |
| | | | | 1,168 | Conformation 3 | 33.24 |
| | AMP-PNP | 513 | 9,724 | 5,176 | Single conformation | 24.41 |
| | ATP + Rbin-1 | 521 | 10,843 | 4,555 | Conformation 1 | 25.09 |
| | | | | 4,173 | Conformation 2 | 24.07 |
| $Mdn1_{AAA2\Delta H2i}$ | apo | 520 | 11,151 | 9,372 | Single conformation | 29.68 |
| | AMP-PNP | 516 | 8,661 | 4,489 | Single conformation | 24.19 |
| | ATP + Rbin-1 | 361 | 5,456 | 1,844 | Conformation 1 | 29.96 |
| | | | | 1,470 | Conformation 2 | 28.01 |
| Mdn1+Rix1-Crb3 | apo | 1635 | 55,410 | 7,132 | Mdn1 unbound Conformation 1 | 27.87 |
| | | | | 13,236 | Mdn1 unbound Conformation 2 | 27.16 |
| | | | | 6,512 | Mdn1 unbound Conformation 3 | 29.48 |
| | | | | 3,859 | Candidate bound | |
| | | | 23,697 | 9,337 | Rix1-Crb3 unbound | 21.53 |

**Table S2. *S. pombe* strains in this work**

| Name | Genotype | Source |
|---|---|---|
| ZB3145 | *h+ ade6-M210 ura4-D18 leu1-32* | Zarateigui lab |
| ZB3147 | *h- ade6-M210 ura4-D18 leu1-32* | "" |
| KJM02 | *h- leu1-32 ade6-M216 ura4Δ::10xtetO-ade6 trp1:nat-clr4p-NLS-TetR-2xflag-clr4ΔCD epe1Δ::kanMX6* | Shipkovenska et al., eLife (2020) |
| KJM03 | *h- leu1-32 ade6-M216 ura4Δ::10xtetO-ade6 trp1:nat-clr4p-NLS-TetR-2xflag-clr4ΔCD epe1Δ::kanMX6 mdn1-E1757K* | "" |
| KJM14 | *h- ade6-M210 ura4-D18 leu1-32 mdn1-E1757K* | This study |
| KJM16 | *h- ADE6::pADH1p-RPL2501-sfGFP ura4-D18 leu1-32 LYS3::SV40-NLS-mCherry::kanMX* | "" |
| KJM17 | *h- ADE6::pADH1p-RPL2501-sfGFP ura4-D18 leu1-32 LYS3::SV40-NLS-mCherry::kanMX mdn1-E1757K* | "" |


1. Shipkovenska, G.; Durango, A.; Kalocsay, M.; Gygi, S. P.; Moazed, D. A conserved RNA degradation complex required for spreading and epigenetic inheritance of heterochromatin. *Elife* **2020**, *9*, e54341.
